# NetImmuno enables residue-resolved prediction of T-cell recognition

**DOI:** 10.64898/2026.12.23.776570

**Authors:** Genhui Zheng, Chuanpeng Dong, Sidharth Raghavan, Nipun A. Verma, Erxi Wu, S. Gail Eckhardt, Chao Cheng, Juan I. Fuxman Bass, Jason H. Huang, Ying Ding, Hannah Carter, Lei Peng, Sidi Chen, Nidhi Sahni, Tao Wang, S. Stephen Yi

## Abstract

Accurate prediction of T cell receptor (TCR) recognition of peptide–major histocompatibility complex (pMHC) is central to understanding antigen-specific immunity. We present NetImmuno, an interaction-aware deep learning framework that transfers peptide–MHC presentation representations to TCR recognition. NetImmuno uses residue-level features from diagonal elements of TCR and pMHC pairwise maps to initialize off-diagonal cross-molecular interactions, which are jointly refined to model compatibility. Across four TCR–pMHC benchmarks, NetImmuno achieved the highest Area Under the Receiver Operating Characteristic Curve (ROC AUC) values. Its interaction maps showed correspondence with experimentally resolved TCR–peptide structural proximity, particularly for CDR3β, and enabled analyses of mutation-sensitive recognition features. In external neoantigen cohorts, combining pMHC presentation with repertoire-conditioned TCR recognition improved candidate prioritization over either component alone, with variable gains across cohorts. Patient-level analyses indicated that repertoire context captures information complementary to antigen presentation. NetImmuno links antigen presentation, residue-level TCR recognition and repertoire-aware neoantigen prioritization.

## Introduction

T cell recognition of peptide–major histocompatibility complex molecules (pMHCs) is a central mechanism of adaptive cellular immunity. Short peptide epitopes, including pathogen-derived antigens, self-antigens and tumor neoantigens, are displayed on the cell surface by MHC molecules and surveyed by diverse T cell receptors (TCRs)^1–3^. In cancer, neoantigens generated by somatic mutations can be recognized by TCRs and elicit antitumor immune responses^4, 5^. These tumor-specific antigens are attractive targets for immune checkpoint blockade, personalized neoantigen vaccines and TCR-engineered cellular therapies^6, 7^. However, peptide–MHC binding alone does not establish immunogenicity: productive T cell recognition additionally requires a compatible TCR to be present and capable of engaging the presented peptide–MHC complex^8, 9^. Accurate characterization of TCR–pMHC recognition is therefore important for understanding antigen-specific immunity and improving the prioritization of candidate immunotherapy targets.

Computational methods have addressed different stages of this process. Peptide–MHC and antigen-presentation predictors, including NetMHCpan^10^, MHCflurry^11^, MHCnuggets^12^, and BigMHC^13^, estimate peptide presentation or MHC-binding likelihood. In parallel, TCR-specificity models, including TCRex^14^, NetTCR^15^, ERGO^16^, TITAN^17^, ATM-TCR^18^, TEINet^19^, PanPep^20^, and TEIM-Res^21^, predict TCR recognition using features such as CDR3 sequences, V/J gene usage or paired αβ TCR information. More recent approaches, including pMTnet^22^, epiTCR^23^ and PISTE^24^, integrate peptide, MHC/HLA and TCR features to model TCR–pMHC recognition more directly. Despite this progress, prediction of TCR recognition remains challenging because experimentally validated TCR–pMHC pairs are sparse, imbalanced and unevenly distributed across epitopes and HLA alleles^25^.

An important limitation of many existing approaches is that they primarily represent recognition as a sequence-level classification problem. Sequence concatenation, globally pooled embeddings or limited pairwise features can support predictive classification, but often provide limited access to the coupled residue-level relationships among TCR, peptide and MHC components^26, 27^. This limits the ability to interrogate which molecular regions contribute to a prediction and how amino-acid substitutions may alter recognition. The challenge is particularly relevant to tumor neoantigens, where a single mutation can affect both peptide–MHC presentation and recognition by TCRs in the available repertoire^28^. Moreover, the data available for peptide–MHC presentation are substantially more abundant than experimentally validated TCR–pMHC recognition data. This difference in data availability creates an opportunity to transfer representations learned from antigen presentation to the more data-limited task of TCR recognition^25, 29^. At the same time, recent studies have raised concerns about the reliability of reported TCR–pMHC interactions, underscoring the need for rigorous dataset curation and evaluation using independent benchmarks^30^.

Here, we introduce NetImmuno, an interaction-aware deep learning framework for MHC class I–restricted TCR–pMHC recognition that integrates antigen-presentation transfer learning with residue-resolved molecular interaction modeling. NetImmuno first pretrains a peptide–MHC encoder on large-scale presentation and binding data, then transfers the learned pMHC representations into a downstream TCR recognition model. The TCR and pMHC branches each generate pairwise residue representations that are assembled into a unified interaction grid. A defining feature of this architecture is the initialization of cross-molecular, off-diagonal interaction blocks using projected diagonal features from the TCR and pMHC pairwise maps. These diagonal features provide contextualized, residue-indexed representations from each molecular partner; their pairwise comparison supplies an informed starting estimate of cross-partner compatibility before joint refinement of the complete interaction grid.

The design is motivated by the distinction between within-molecule context and between-molecule compatibility. A diagonal element of a pairwise map summarizes the learned representation associated with an individual residue within its molecular sequence context. Projecting residue representations from the two partners into a shared space and comparing them provides a simple, position-specific mechanism for initializing candidate cross-molecular relationships. This is intended to retain residue-level context while allowing the subsequent network to learn which TCR and pMHC positions are jointly informative. We assessed the learned interaction representations by comparing them with residue-proximity patterns in experimentally resolved TCR–pMHC structures. Diagonal-feature seeding provides a residue-indexed initialization of cross-partner features, which the refinement network subsequently updates across the complete interaction grid.

Beyond pairwise recognition prediction, NetImmuno is designed to connect molecular recognition with the repertoire in which candidate TCRs may occur. Antigen-presentation models characterize whether a peptide can be displayed by a given HLA molecule, but do not establish whether a potentially compatible TCR is represented in a repertoire. Repertoire-conditioned recognition adds this distinct layer by evaluating candidate peptide–HLA complexes against observed TCR sequences and summarizing the predicted recognition potential within that repertoire. This distinction is biologically important for neoantigen prioritization: two peptides with similar presentation potential may differ in their predicted compatibility with the available TCR repertoire. When patient-matched repertoires are unavailable, disease-matched reference repertoires can provide a proxy for repertoire-conditioned recognition potential, although they cannot establish patient-specific cognate recognition.

We evaluated NetImmuno across four TCR–pMHC benchmarks and additional group-disjoint generalization settings. We also assessed the learned interaction representations against experimentally resolved TCR–pMHC structures, examined mutation-sensitive predictions, and applied the framework to independent neoantigen datasets and clinical cohorts. In the external neoantigen analyses, pMHC presentation and repertoire-conditioned recognition were evaluated separately and in combination to determine whether they contributed complementary information to candidate ranking. Training and evaluation datasets were independently audited for record overlap; no overlap was identified between downstream training and benchmark evaluation datasets. Together, these analyses establish NetImmuno as a framework for integrating transferable antigen-presentation representations, residue-level TCR–pMHC interaction modeling and repertoire-conditioned recognition.

## Results

### NetImmuno - Model architecture

We developed an interaction-aware deep learning framework, NetImmuno, for predicting T cell receptor (TCR) recognition of peptide–major histocompatibility complex class I (pMHC-I) molecules. The framework followed a two-stage learning strategy that transfers knowledge from peptide–MHC presentation modeling to TCR–pMHC recognition prediction (**Figure 1a**). In the first stage, a pMHC encoder was pretrained on large-scale peptide–MHC data to learn generalizable antigen-presentation representations. In the second stage, the pretrained pMHC encoder was transferred to the downstream TCR–pMHC recognition model and kept frozen, where its learned representations were integrated with TCR-derived features to predict TCR–pMHC recognition probability (**Figure 1b**).

**Figure 1.**
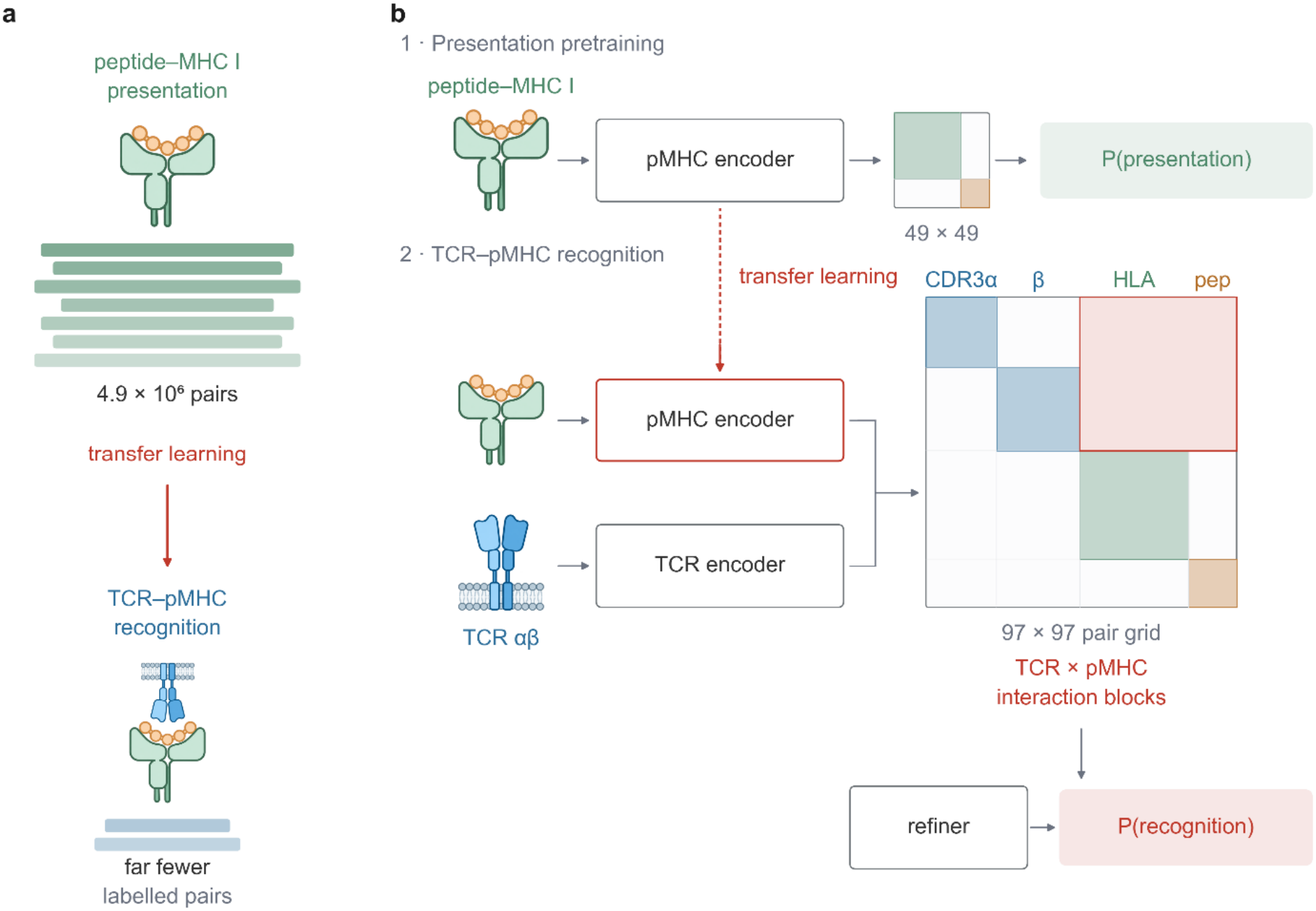
NetImmuno architecture for interaction-aware TCR–pMHC recognition prediction. **(a)** Conceptual overview of NetImmuno. NetImmuno first learns peptide–MHC class I presentation from a large-scale peptide–MHC dataset and then transfers this knowledge to the more data-limited task of TCR–pMHC recognition prediction. **(b)** Detailed architecture of NetImmuno. In **Stage 1**, the MHC pseudo-sequence and peptide sequence are encoded by a pMHC encoder to learn peptide–MHC presentation features and to predict the probability of presentation. In **Stage 2**, the pretrained pMHC encoder is transferred to the downstream TCR–pMHC recognition task and combined with a TCR encoder for paired TCRαβ sequences. The resulting pMHC and TCR residue-level representations are assembled into a unified pairwise interaction grid containing intra-molecular and cross-molecular interaction blocks. This interaction grid is further refined by a pairwise interaction module (“refiner”), and the final refined representation is used to predict the probability of TCR–pMHC recognition.

The model consists of four major components: (1) a pMHC encoder that transforms an MHC pseudo-sequence and peptide sequence into a pairwise pMHC representation; (2) a TCR encoder that constructs a pairwise representation from TCRα and TCRβ sequences when both chains are available; (3) an interaction module that assembles the pMHC and TCR pairwise representations into a unified interaction grid through block-diagonal concatenation and optional off-diagonal interaction seeding; and (4) a U-Net-style pairwise refinement module followed by a prediction head that produces a TCR–pMHC recognition score. This architecture integrates pretrained antigen-presentation features with residue-level TCR–pMHC interaction modeling.

The off-diagonal interaction seeding step is designed to provide the refinement network with an informed, residue-resolved initialization of cross-molecular relationships. Diagonal elements of each pairwise map retain the learned representation associated with individual TCR or pMHC residues in the context of their respective molecular sequences. Projecting these residue representations into a shared latent space and computing pairwise compatibility scores creates position-specific initial features for TCR–pMHC residue pairs. The subsequent full-grid refinement network jointly updates these seeded cross-molecular features and the within-molecule pairwise representations. Dataset statistics for pretraining, benchmark evaluation, mutation analysis, and cohort analysis are summarized in **Supplementary Table 1**.

### NetImmuno enables TCR–pMHC recognition prediction across independent benchmarks

We first evaluated NetImmuno across four TCR–pMHC benchmark settings: IMMREP22, IMMREP23, PISTE, and an independent unseen dataset from Lu et al. (**Fig. 2a**). NetImmuno achieved PR-AUC values of 0.715, 0.420, 0.360, and 0.742, respectively, and ROC-AUC values of 0.904, 0.681, 0.669, and 0.658 (**Fig. 2b–f**).

**Figure 2.**
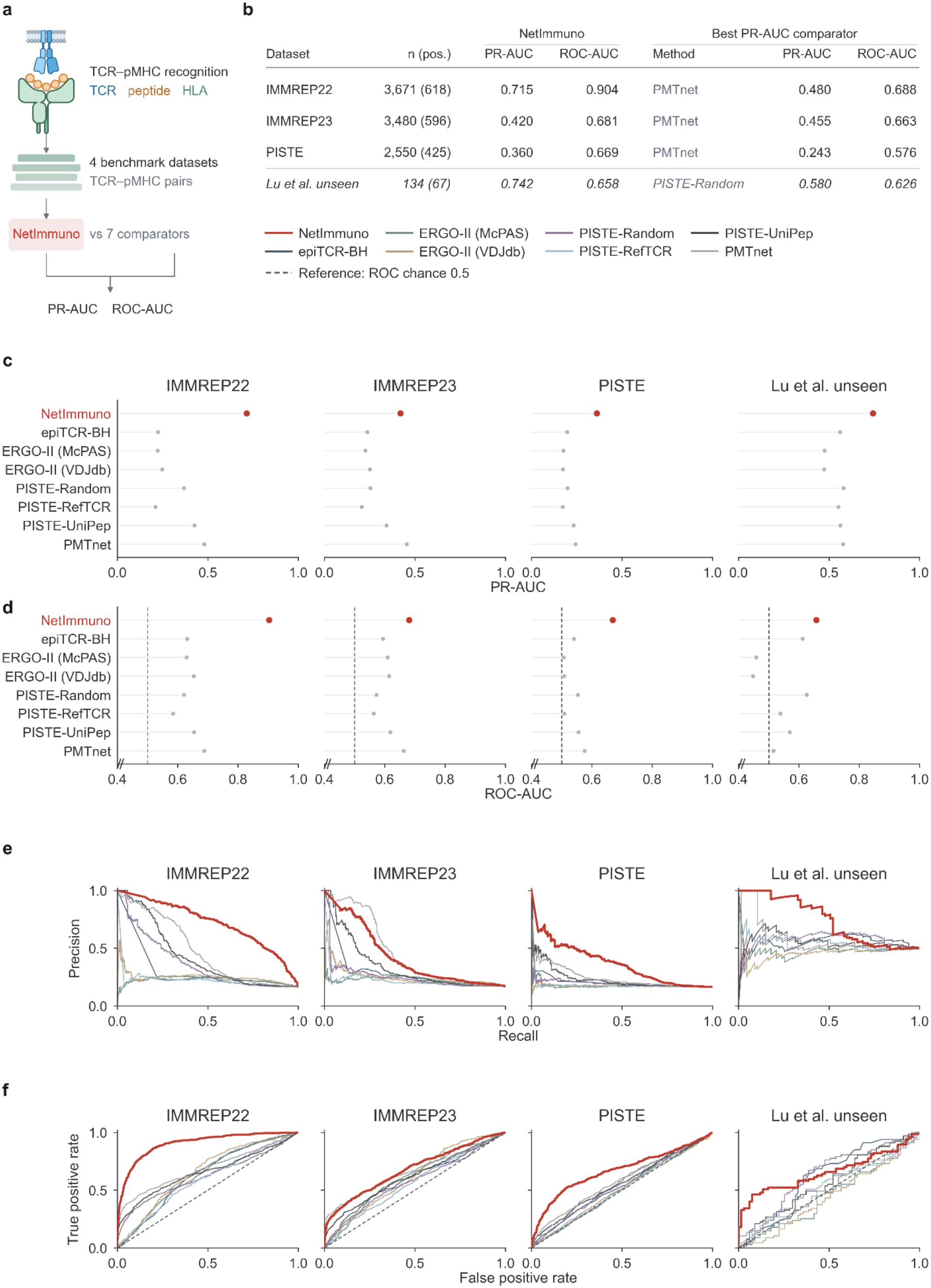
Benchmark evaluation of NetImmuno across multiple TCR–pMHC datasets. **a)** Overview of the benchmark evaluation, in which NetImmuno was assessed against seven comparison methods across four TCR–pMHC datasets using precision–recall area under the curve (PR-AUC) and receiver operating characteristic area under the curve (ROC-AUC). **b)** Summary of dataset sizes, positive examples, NetImmuno performance, and the best-performing comparator by PR-AUC for IMMREP22, IMMREP23, PISTE, and the independent unseen dataset from Lu et al.; the corresponding ROC-AUC for the same comparator is also shown. **c)** PR-AUC comparison across methods for each benchmark dataset. **d)** ROC-AUC comparison across methods. Vertical dashed lines indicate random discrimination (ROC-AUC = 0.5); the x-axes begin at 0.4 for visualization. **e)** Precision–recall curves for the four benchmark datasets. Dashed horizontal lines indicate dataset-specific positive-class prevalence baselines. **f)** Corresponding receiver operating characteristic curves; dashed diagonal lines indicate random discrimination. NetImmuno achieved the highest PR-AUC on IMMREP22, PISTE, and the Lu et al. unseen dataset, while PMTnet achieved a higher PR-AUC on IMMREP23. NetImmuno achieved the highest ROC-AUC among the evaluated methods across all four benchmark datasets.

Across the precision–recall benchmarks, NetImmuno achieved the highest PR-AUC on IMMREP22, PISTE, and the Lu et al. unseen dataset (**Fig. 2b,c,e**). On IMMREP23, NetImmuno achieved a PR-AUC of 0.420, whereas PMTnet achieved the highest value of 0.455. The corresponding precision–recall curves showed the same overall pattern across datasets (**Fig. 2e**). Class prevalence differed substantially across benchmarks, including a positive fraction of 0.50 in the Lu et al. dataset; dataset-specific prevalence baselines are therefore shown directly in the figure.

ROC-AUC analysis provided a complementary assessment of ranking performance (**Fig. 2b,d,f**). NetImmuno achieved the highest ROC-AUC among the evaluated methods on all four datasets, with values of 0.904 on IMMREP22, 0.681 on IMMREP23, 0.669 on PISTE, and 0.658 on the Lu et al. unseen dataset. Together, these benchmark results show that NetImmuno achieves competitive predictive performance across heterogeneous TCR–pMHC evaluation settings under both precision–recall- and ROC-based assessments.

To further examine how benchmark composition related to performance, we pooled the four benchmark datasets and stratified predictions by HLA-I allele and peptide length (**Supplementary Fig. 1**). Performance varied across HLA strata, particularly among alleles represented by relatively few unique peptides, whereas several larger strata showed above-chance discrimination across multiple methods. Peptide-length-stratified analyses similarly revealed variation among 8–11-mer groups, without identifying a single peptide length that consistently accounted for the overall benchmark performance patterns. These analyses provide a composition-aware assessment of model performance while highlighting the limited representation of several HLA strata.

We next assessed generalization to TCR sequences, peptide epitopes, HLA alleles, and TCR–epitope combinations absent from the corresponding downstream supervised training splits, using group-disjoint evaluation (**Supplementary Table 2**). NetImmuno achieved a pooled PR-AUC of 0.581 and ROC-AUC of 0.885 for unseen TCRs, and similar performance for unseen TCR–epitope combinations, with a PR-AUC of 0.581 and ROC-AUC of 0.883. Generalization to unseen epitopes and HLA alleles was more challenging, with PR-AUC values of 0.221 and 0.192, respectively. These findings indicate stronger predictive performance for previously unseen TCR identities and TCR–epitope combinations than for epitopes or HLA contexts absent from downstream supervised training.

To assess whether the learned pMHC and TCR representations contributed to predictive performance, we performed encoder ablation analyses (**Supplementary Table 3**). Replacing the pretrained pMHC encoder with a randomly initialized and frozen encoder reduced PR-AUC from 0.659 ± 0.027 to 0.579 ± 0.020 on IMMREP22 and from 0.470 ± 0.008 to 0.412 ± 0.053 on IMMREP23. Randomizing and freezing the TCR encoder also reduced performance, with particularly clear effects on PISTE, where the full model achieved 0.174 ± 0.002 compared with 0.128 ± 0.009 and 0.122 ± 0.018 for the random-frozen pMHC and TCR variants, respectively. Performance on the Lu et al. unseen dataset was more variable across seeds. Together, these ablations support contributions from both antigen-presentation pretraining and learned TCR representations to NetImmuno performance.

Finally, we evaluated the pretrained peptide–MHC prediction component against established MHC binding and immunogenicity predictors across three complementary benchmark settings (**Supplementary Figs. 2–4**). In the strict-overlap benchmark, comprising 4,153 peptide–MHC examples with predictions available across the evaluated methods, NetImmuno achieved a PR-AUC of 0.744, comparable to the highest-performing predictor, NetMHCpan 4.1 BA (0.745; **Supplementary Fig. 2**). In the universal benchmark, NetImmuno achieved the highest ROC-AUC of 0.622 while remaining competitive in PR-AUC (**Supplementary Fig. 3**). On the ConvNeXt-MHC benchmark, NetImmuno achieved a ROC-AUC of 0.951 and PR-AUC of 0.945, demonstrating competitive performance against established MHC binding predictors (**Supplementary Fig. 4**).

**Figure 3.**
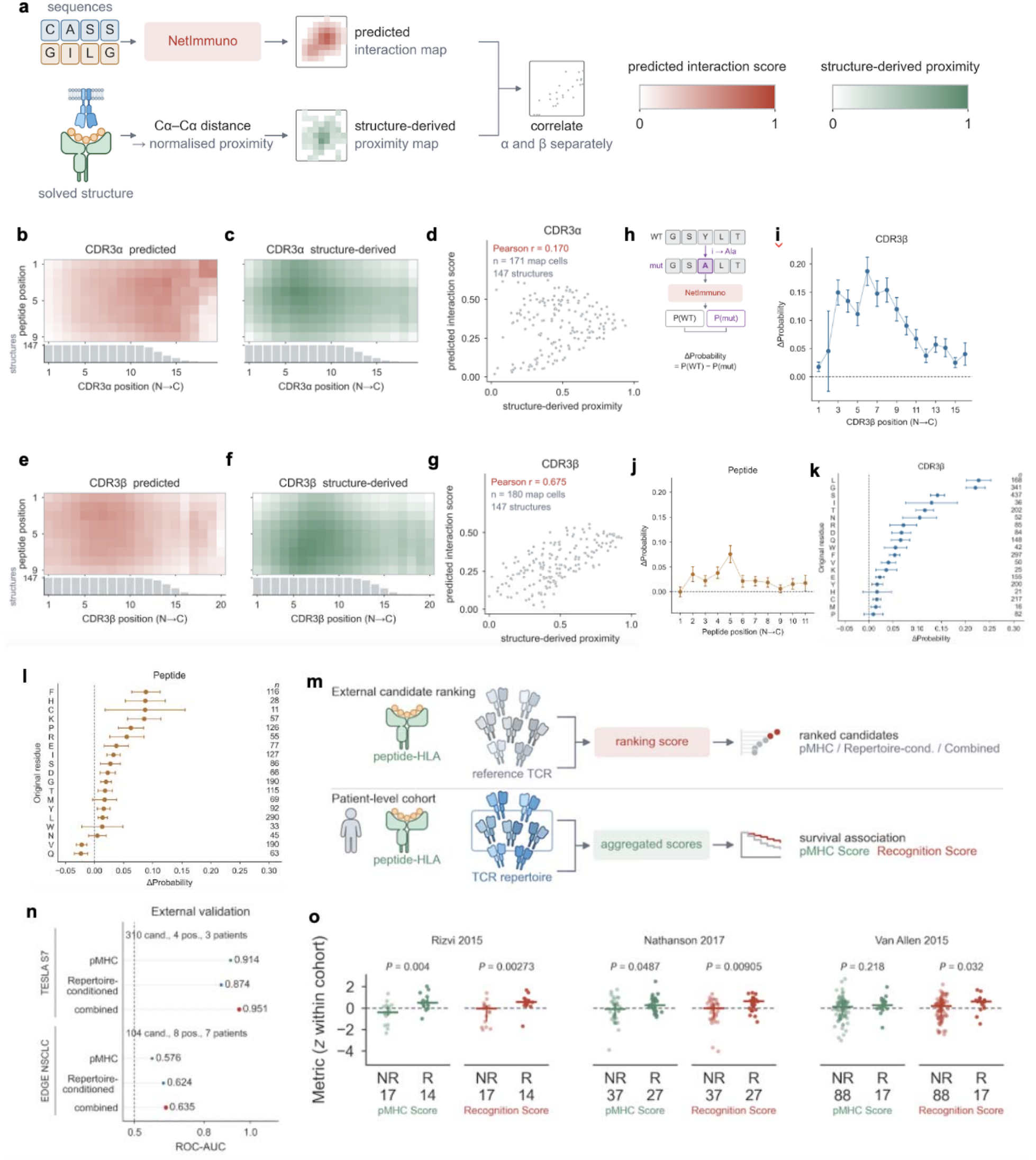
NetImmuno-predicted TCR–peptide interaction maps partially recapitulate structure-derived proximity patterns. **a)** Schematic overview of the comparison between NetImmuno-predicted interaction maps and structure-derived residue-proximity maps from 147 experimentally resolved TCR–pMHC structures. **b**,**c)** Average predicted and structure-derived CDR3α–peptide maps, respectively. **d)** Correlation between predicted interaction and structure-derived proximity scores for CDR3α (Pearson r = 0.170; n = 171 map cells). **e**,**f)** Corresponding predicted and structure-derived CDR3β–peptide maps. **g)** Correlation for CDR3β (Pearson r = 0.675; n = 180 map cells). Scores were normalized separately to 0–1 for visualization. Histograms below the heatmaps indicate positional structural coverage. Coverage decreased markedly toward the CDR3α C terminus: positions 1–10 were represented in all 147 structures, whereas position 17 was represented in eight structures and positions 18–19 in only one structure each. Overall, predicted interaction patterns showed stronger structural correspondence for CDR3β than CDR3α. **h)** Schematic of the in silico alanine-scanning procedure, in which each CDR3β or peptide residue was individually replaced with alanine and the resulting change in predicted recognition was calculated. **i)** Position-wise alanine-scanning effects across CDR3β residues, indexed from the N terminus. **j)** Position-wise effects across peptide residues. **k)** Alanine-scanning effects grouped by the identity of the original CDR3β residue. **l)** Corresponding residue-type effects for peptide residues. Points indicate mean ΔProbability and error bars indicate SEM. For residue-type analyses, the number of observations contributing to each estimate is shown to the right of each residue. Dashed reference lines indicate ΔProbability = 0. **m)** Schematic overview of NetImmuno applications across analytical settings: external neoantigen candidate prioritization using disease-matched reference TCR repertoires, patient-level clinical response and survival analyses using aggregated presentation and recognition scores. **n)** External neoantigen validation in the independent TESLA melanoma cohort (310 peptide–HLA candidates, four positives, three patients) and the prospective EDGE non-small-cell lung cancer (NSCLC) cohort (104 candidates, eight positives, seven patients). Candidate-level ROC-AUC values are shown for the peptide–MHC score (pMHC), repertoire-conditioned recognition score, and combined score. For TESLA, the respective ROC-AUC values were 0.914, 0.874, and 0.951; for EDGE, they were 0.576, 0.624, and 0.635. Repertoire-conditioned scores were calculated using independent disease-matched reference TCR repertoires rather than patient-matched cognate TCRs. The EDGE analysis used paired TCRαβ sequences, whereas the TESLA analysis did not use paired αβ receptors. Combined scores were calculated using dataset-specific integration rules. **o)** Associations between NetImmuno-derived patient-level measures and clinical response across three immunotherapy cohorts. Patient-level pMHC Score and Recognition Score were compared between non-responders (NR) and responders (R) in the Rizvi NSCLC (n = 31), Nathanson melanoma (n = 64), and Van Allen melanoma (n = 105) cohorts. Patient-level scores were calculated by averaging the 20 highest-scoring neoantigen candidates, with Recognition Score incorporating the mean of the ten highest TCR recognition predictions per candidate from disease-matched reference repertoires. Clinical response was defined according to the corresponding study: durable clinical benefit in Rizvi, study-defined clinical benefit in Nathanson, and complete or partial response in Van Allen. Each point represents one patient; horizontal bars and whiskers indicate medians and interquartile ranges. P values were calculated using two-sided Mann–Whitney tests.

Together, across four independent benchmarks, NetImmuno achieved the highest PR-AUC in three datasets and the highest ROC-AUC in all four, demonstrating competitive performance across heterogeneous evaluation settings. However, performance varied with benchmark composition and generalization context. In particular, predictions for previously unseen TCRs and TCR–epitope combinations were more accurate than predictions involving epitopes or HLA alleles absent from downstream supervised training. These results highlight both the value of transferred antigen-presentation representations and the remaining challenges in generalizing TCR recognition across previously unobserved antigenic contexts.

### NetImmuno interaction representations recapitulate aspects of structural TCR–peptide organization

To determine whether the residue-level interaction representations learned by NetImmuno contain structurally meaningful information, we compared model-derived TCR–peptide interaction maps with structure-derived residue-proximity maps obtained from experimentally resolved TCR–pMHC complexes (**Fig. 3a**). The structural benchmark comprised 147 manually curated MHC class I TCR–pMHC structures, with the included PDB structures listed in **Supplementary Table 4**. To facilitate comparison across complexes, we restricted the analysis to structures containing peptides of nine or fewer amino acids. Predicted interaction scores and structure-derived proximity scores were averaged across available complexes and normalized separately to the range 0–1 for visualization.

For the CDR3α–peptide interface, NetImmuno produced a non-uniform interaction pattern across CDR3α and peptide positions (**Fig. 3b**). The corresponding structure-derived proximity map also showed positional organization across the interface (**Fig. 3c**). Residue-pair-level comparison revealed a weak positive association between predicted interaction scores and structure-derived proximity scores (Pearson r = 0.170; **Fig. 3d**), indicating limited correspondence between the learned CDR3α representation and structural proximity. Notably, structural coverage decreased substantially toward the terminal CDR3α positions, making the averaged interaction patterns in these regions sensitive to individual structures. The observed positional differences between the predicted and structure-derived maps were not attributable to residue-indexing or plotting errors, indicating that positional biases remain in the learned interaction representation.

A substantially stronger correspondence was observed for the CDR3β–peptide interface. The predicted CDR3β–peptide representation showed a stronger correspondence with structure-derived residue proximity than the CDR3α–peptide representation, suggesting that the learned features capture aspects of the positional organization of the recognition interface (**Fig. 3e,f**). Residue-pair-level comparison yielded a Pearson correlation of r = 0.675 between predicted interaction scores and structure-derived proximity scores (**Fig. 3g**). This stronger correspondence may partly reflect differences in the abundance and diversity of TCRα and TCRβ sequences in the downstream training data, although a direct causal relationship has not been established.

Together, these results indicate that the residue-level representations learned by NetImmuno contain interaction signals that partially align with experimentally resolved TCR–peptide structural organization, with substantially stronger correspondence at the CDR3β–peptide interface than at the CDR3α–peptide interface. Importantly, these interaction maps were learned from sequence-based recognition data rather than direct structural supervision. Their correspondence with structure-derived proximity provides evidence of structure-associated residue-level organization beyond a global recognition score.

### *In silico* mutagenesis identifies mutation-sensitive determinants of TCR–pMHC recognition

We first examined whether the pretrained pMHC branch recovered established MHC class I peptide-binding characteristics through systematic *in silico* amino-acid substitution analysis (**Supplementary Fig. 5a-c**). Using experimentally identified nine-residue ligands from the MHC Motif Atlas, we evaluated six HLA-I alleles and quantified the sensitivity of model predictions to all 20 amino-acid substitutions at each peptide position. The primary MHC class I anchor positions, P2 and P9, were the two most substitution-sensitive positions for all six alleles. Model-derived amino-acid preferences at these positions showed positive agreement with experimentally observed ligand motifs, with Spearman correlations ranging from 0.46 to 0.82 at P2 and from 0.72 to 0.90 at P9. The highest-ranked P2 residue matched the experimentally most frequent residue for five of the six alleles. Notably, the model recovered the contrasting P2 preferences of HLA-B27:05 and HLA-B44:02, favoring arginine and glutamate, respectively (**Supplementary Fig. 5d–f**). Mismatched-HLA controls showed allele-dependent changes in substitution sensitivity, although these comparisons did not independently establish anchor-position specificity. Because the reference ligand data partially overlapped with the pMHC pretraining corpus, these findings were interpreted as recovery of established allele-dependent peptide-binding preferences rather than fully independent external validation.

Having examined the allele-specific peptide-binding preferences learned by the pretrained pMHC branch, we next investigated whether the complete NetImmuno model could support residue-level interrogation of TCR–pMHC recognition. We performed *in silico* alanine scanning across TCR CDR3β and peptide sequences using structurally characterized TCR–pMHC complexes (**Fig. 3h, Supplementary Table 5**). At each position, the original residue was replaced with alanine, and the perturbation effect was quantified as ΔProbability = Probability (WT) − Probability (mutant). Positive ΔProbability indicates a decrease in predicted recognition following alanine substitution, consistent with a favorable contribution of the original residue to the model’s predicted recognition score.

Across CDR3β positions, alanine substitution produced non-uniform effects on predicted recognition (**Fig. 3i**). The largest average reductions were concentrated in the central portion of CDR3β, particularly around positions 3–10, with the strongest effect near position 6, whereas terminal positions showed weaker or more variable changes. This pattern indicates that NetImmuno is sensitive to localized sequence perturbations within CDR3β rather than relying solely on global TCR sequence properties.

Peptide residues showed similarly heterogeneous perturbation effects (**Fig. 3j**). The strongest average decrease in predicted recognition was observed at peptide position 5, while flanking and several C-terminal positions showed more modest or variable effects. These results indicate that NetImmuno distinguishes position-specific effects within the peptide sequence and responds differently to individual residue substitutions.

We next grouped alanine-substitution effects by the identity of the original residue. Within CDR3β, alanine replacement produced larger average decreases for several residue types, including L, G, S, I, T, and N (**Fig. 3k**). Peptide residues likewise showed residue-type-dependent effects, with substitutions of F, H, C, K, and P producing relatively larger decreases in predicted recognition (**Fig. 3l**). Although the magnitude of these effects varied across complexes, the overall pattern was non-uniform across both residue position and amino-acid identity.

We further examined HLA-dependent recognition using an experimentally characterized HLA-B*44 micropolymorphism series involving the LC13 TCR, two peptide ligands (EEYLQAFTY and EEYLKAWTF), and three closely related HLA subtypes (B44:02, B44:03, and B44:05; **Supplementary Fig. 6**). Holding the TCR and peptide sequences constant, we compared NetImmuno predictions with published surface plasmon resonance measurements. For EEYLQAFTY, the complete model reproduced the experimentally observed subtype ranking, with B44:05 showing the strongest measured binding (K_*D*_ = 49 *µ*M) and receiving the highest predicted recognition score, followed by B44:02 ( 189 *µ*M), whereas B44:03 showed no detectable binding within the reported assay range (K_*D*_ > 200 *µ*M) and received the lowest score. For EEYLKAWTF, the model also assigned the lowest recognition score to B44:03, although the predicted ordering of B44:02 and B44:05 differed from their similar experimental affinities (1.30 and 1.54 μM). The pretrained pMHC branch alone did not reproduce these subtype rankings, indicating different HLA-dependent prediction patterns between the complete recognition model and its presentation component. This illustrative case study demonstrates sensitivity to HLA micropolymorphisms without establishing a direct molecular mechanism or generalizable HLA-dependent TCR residue preferences.

Together, these analyses demonstrate that NetImmuno can be used not only to assign an overall TCR–pMHC recognition score but also to examine how specific sequence perturbations affect model predictions. The recovery of established MHC class I anchor preferences by the pretrained pMHC branch and the HLA-B*44 micropolymorphism case study provide complementary evidence of allele-dependent prediction patterns. These findings motivate further investigation of mutation-sensitive determinants of TCR–pMHC recognition while distinguishing peptide–MHC presentation preferences from TCR-dependent recognition effects.

### Repertoire-conditioned recognition provides complementary information for neoantigen prioritization

We next investigated whether NetImmuno could extend beyond benchmark TCR–pMHC classification to external neoantigen prioritization and repertoire-informed patient-level analyses (**Fig. 3m**). We first evaluated NetImmuno in two independent cancer datasets containing experimentally tested peptide–HLA candidates, examining whether peptide–MHC presentation and repertoire-conditioned TCR recognition provided complementary information for identifying immunogenic candidates. Because patient-matched cognate TCRs were not available in these datasets, recognition scores were calculated using independent, disease-matched reference TCR repertoires, representing predicted recognition potential within the corresponding repertoire.

In the TESLA melanoma validation set^31^ (310 candidates; four positives), the combined score achieved an ROC-AUC of 0.951, compared with 0.914 for pMHC presentation and 0.874 for repertoire-conditioned recognition (**Supplementary Table 6**); it recovered three of four positives among the top 20 candidates (**Fig. 3n**). In the prospective EDGE NSCLC set^32^ (104 candidates; eight positives), the corresponding ROC-AUCs were 0.635, 0.576 and 0.624 (**Fig. 3n**). The score-integration procedures differed between cohorts: TESLA used the mean of the top ten TCR scores and an equal-weight arithmetic mean of pMHC and TCR scores, whereas EDGE used the mean of the top ten TCR logits and an average of percentile ranks. The results therefore support complementary ranking information, while the small positive sets and cohort-specific scoring limit claims of generalizable clinical performance.

We further extended NetImmuno to patient-level clinical response analysis across four immunotherapy cohorts (**Fig. 3o**). Patient-level pMHC Score and Recognition Score were obtained by aggregating predictions across patient-specific neoantigen candidates, with the latter additionally incorporating TCR recognition predictions from disease-matched reference repertoires. In the Rizvi NSCLC cohort^33^, both pMHC Score and Recognition Score were significantly higher in patients with durable clinical benefit than in those without benefit (P = 0.0040 and P = 0.0027, respectively). Similar associations were observed in the Nathanson melanoma cohort^34^, where both pMHC Score (P = 0.0487) and Recognition Score (P = 0.0091) distinguished patients according to clinical benefit. In the Van Allen melanoma cohort^35^, Recognition Score was significantly associated with clinical response (P = 0.0320), whereas pMHC Score showed a weaker association (P = 0.218). We further examined mutant-associated recognition measures in the Nivolumab Evolution melanoma cohort using patient-matched pretreatment TCR repertoires. Immunogenic Neoantigen Load (INAL) was significantly higher in responders than non-responders (P = 0.0163), whereas the predicted mutant-preferring TCR clonotype count showed a smaller difference (P = 0.292). These analyses demonstrated associations between NetImmuno-derived patient-level measures and clinical response across multiple immunotherapy cohorts.

The distinction between presentation and repertoire-conditioned recognition was also reflected in the patient-level analyses: the two scores showed partially distinct patterns of association across cohorts, with recognition scores providing additional discriminatory information in some settings where pMHC scores alone were less strongly associated with response. These analyses support the use of repertoire-conditioned recognition as a complementary computational feature, while not establishing prospective clinical utility or direct antigen-specific T-cell activity.

We also examined the relationship between repertoire-conditioned recognition and patient survival in an independent glioblastoma neoantigen vaccine cohort^36^. Across eight patients, higher patient-level recognition scores showed positive correlations with overall survival (Pearson r = 0.37; **Supplementary Fig. 7a**) and progression-free survival (Pearson r = 0.32; **Supplementary Fig. 7b**). Patient-specific paired TCRαβ repertoires were available for Patients 7 and 8, whereas the remaining patients were evaluated using a pooled reference repertoire. These results provided an additional patient-level assessment of the relationship between predicted TCR recognition and clinical outcomes.

To further investigate the clinical relevance of NetImmuno predictions, we evaluated their associations with patient survival from two complementary perspectives. First, we examined mutant-associated recognition using neoantigen and TCR clonotype counts derived from patient-matched repertoires. Second, we evaluated patient-level antigen-presentation and repertoire-conditioned recognition scores across independent clinical cohorts. These complementary analyses examined the relationship between NetImmuno-derived recognition measures and survival outcomes using distinct metrics and clinical datasets.

We first examined mutant-associated recognition measures in the Nivolumab Evolution cohort^37^, comprising 27 patients receiving anti-PD-1 treatment (**Supplementary Fig. 8a-d**). Patient-specific pretreatment CDR3β clonotypes were evaluated against mutant peptide–HLA candidates and their matched wild-type counterparts. INAL quantified the number of unique mutant peptide sequences with at least one predicted TCR interaction favoring the mutant over its matched wild-type counterpart, whereas the predicted mutant-preferring TCR clonotype count represented the number of unique CDR3β clonotypes exhibiting such predicted preference. Patients with higher INAL showed significantly longer progression-free survival (PFS; HR = 0.27, 95% CI: 0.08–0.92; log-rank P = 0.0264; **Supplementary Fig. 8a**), with a similar trend observed for overall survival (OS; HR = 0.19, 95% CI: 0.03–1.48; log-rank P = 0.0774; **Supplementary Fig. 8b**). Higher predicted mutant-preferring TCR clonotype counts were also associated with improved PFS (HR = 0.24, 95% CI: 0.08–0.67; log-rank P = 0.00315; **Supplementary Fig. 8c**) and OS (HR = 0.30, 95% CI: 0.10–0.91; log-rank P = 0.0253; **Supplementary Fig. 8d**). These results linked mutant-associated recognition measures with survival outcomes in patients receiving nivolumab treatment.

To further contextualize these survival associations, we examined conventional mutation- and neoantigen-related measures, including mutation load, neoantigen load, neopeptide load, predicted binder burden, and a candidate-derived HAPS-like proxy (**Supplementary Fig. 9a–e**). None of these comparator measures significantly separated patients according to OS, with log-rank P values of 0.69, 0.69, 0.69, 0.29, and 0.17, respectively. These comparisons provided additional clinical context for the associations observed with NetImmuno-derived recognition measures.

We next evaluated patient-level antigen-presentation and recognition scores in the independent Nathanson melanoma and Rizvi NSCLC cohorts (**Supplementary Fig. 10a-d**). In the Nathanson cohort (n = 64), patients with higher pMHC Score showed a trend toward longer OS (HR = 0.61, 95% CI: 0.31–1.20; log-rank P = 0.149; **Supplementary Fig. 10a**). Recognition Score showed greater separation between high- and low-score groups (HR = 0.53, 95% CI: 0.27–1.05; log-rank P = 0.0661; **Supplementary Fig. 10b**). In the Rizvi cohort (n = 34), higher pMHC Score was significantly associated with improved PFS (HR = 0.29, 95% CI: 0.12–0.73; log-rank P = 0.0052; **Supplementary Fig. 10c**). Similarly, higher Recognition Score was associated with longer PFS (HR = 0.34, 95% CI: 0.14–0.84; log-rank P = 0.0138; **Supplementary Fig. 10d**). These findings extended the observed associations between NetImmuno-derived presentation and recognition scores and patient survival across independent melanoma and NSCLC cohorts, complementing the mutant-associated recognition analyses in the Nivolumab Evolution cohort.

Finally, we examined longitudinal repertoire-conditioned recognition in a personalized melanoma neoantigen vaccine cohort^38, 39^. The analysis included 142 HLA-I peptide candidates from Patients 2–6 with published week-16 CD8 IFN-γ ELISpot annotations. Each candidate was evaluated against the corresponding patient’s longitudinal bulk CDR3β repertoire, with recognition scores weighted by clonotype frequency at each sampling time. Longitudinal patterns varied across patients, with Patients 2, 3, 5, and 6 showing relatively small changes from their prevaccination baselines (**Supplementary Fig. 11a–d**). In Patient 4, ELISpot-positive candidates exhibited increased frequency-weighted recognition scores following vaccination, reaching a peak change of approximately 0.016 relative to baseline, whereas ELISpot-negative candidates showed a smaller increase of approximately 0.005 (**Supplementary Fig. 12a**). To characterize the accompanying repertoire dynamics, we examined five selected CDR3β motif families across longitudinal sampling stages (**Supplementary Fig. 12b**). The GRNE motif-family frequency increased following vaccination and remained elevated during subsequent follow-up, reaching approximately 1.14% of the bulk TRB repertoire, whereas SGNT and other motif families displayed distinct temporal patterns. Notably, the late GRNE enrichment was predominantly driven by a single expanded clonotype that had previously been annotated as recognizing an Epstein–Barr virus (EBV) antigen in an independent study^40^. Corresponding analyses across additional patients further characterized longitudinal changes in TCR motif-family frequencies (**Supplementary Fig. 11e**).

Together, these analyses demonstrate the potential of combining antigen-presentation and repertoire-conditioned TCR recognition predictions for neoantigen candidate prioritization. Independent evaluations in TESLA and EDGE showed that the integrated approach provided complementary information, although the magnitude of improvement varied across cohorts. Additional patient-level analyses identified exploratory associations between NetImmuno-derived recognition measures and immunotherapy outcomes. Because several analyses relied on reference rather than patient-matched cognate TCR repertoires, and because clinical cohorts varied in size and available annotations, these findings should be interpreted as hypothesis-generating rather than evidence of prospective clinical predictive utility.

## DISCUSSION

NetImmuno addresses a central challenge in computational immunology: antigen presentation and T-cell receptor recognition are biologically coupled processes, but are often modeled separately. Peptide–MHC binding establishes the potential for antigen presentation but does not determine whether a compatible TCR is available to recognize the presented complex. Conversely, sequence-based TCR recognition models can provide prediction scores without explicitly representing the residue-level relationships among TCR, peptide and MHC. NetImmuno connects these tasks through transfer learning from large-scale peptide–MHC presentation data and a unified interaction grid that represents within-molecule and cross-molecular residue relationships. In particular, off-diagonal interaction seeding uses contextualized residue features from the TCR and pMHC pairwise maps to initialize cross-partner relationships before joint refinement. This design provides an interpretable computational representation of candidate residue-level interactions while avoiding the assumption that learned interaction scores are direct measurements of physical contacts.

The central advance of NetImmuno is not simply the integration of peptide, MHC and TCR sequence information, but the transfer of antigen-presentation representations into an explicitly structured residue-level interaction framework. This design creates a computational interface between two biologically connected but differently data-abundant recognition processes, enabling both predictive modeling and systematic interrogation of mutation-sensitive molecular features. A broader implication of residue-level modeling is the possibility of moving from interaction prediction toward mechanistic hypothesis generation. Unlike methods that provide only an aggregate recognition score, structured interaction representations can be interrogated to identify sequence positions and molecular regions that may influence predicted compatibility. This capability could complement experimental approaches such as structural analysis, mutational scanning, and functional T-cell assays by helping prioritize candidate recognition determinants.

A further contribution of NetImmuno is the ability to incorporate TCR repertoire context into neoantigen assessment. Conventional neoantigen prioritization emphasizes properties of the candidate antigen, including mutation-derived sequence features and peptide–MHC presentation. These properties describe whether a peptide may be displayed, but do not address whether the repertoire contains TCR sequences predicted to recognize that peptide– HLA complex. Repertoire-conditioned recognition therefore adds a distinct biological dimension: it evaluates candidate antigens in the context of the TCR sequences available for analysis. The TESLA and EDGE applications illustrate why this distinction may matter. In both datasets, combining presentation and repertoire-conditioned recognition scores improved ranking relative to either component alone, although the magnitude of improvement varied and was more modest in EDGE. The patient-level analyses further showed that presentation and recognition measures were not interchangeable and could exhibit different associations across cohorts. Together, these findings support repertoire-conditioned recognition as a complementary prioritization feature rather than a replacement for antigen-presentation prediction.

Extending molecular TCR–pMHC recognition predictions to patient-level and longitudinal applications offers opportunities to investigate immune recognition beyond individual TCR–pMHC interactions, but introduces additional challenges in biological interpretation. Across multiple immunotherapy cohorts, NetImmuno-derived measures showed associations with clinical response and survival outcomes using complementary approaches based on mutant-associated recognition counts and patient-level presentation and recognition scores. However, these measures capture different aspects of predicted immune recognition and require careful interpretation. In particular, INAL quantifies mutant peptide sequences with predicted preferential recognition, whereas the mutant-preferring TCR clonotype count reflects the number of TCR clonotypes exhibiting such predictions. In the Nivolumab Evolution cohort, the peptide-level INAL measure was identical to the matched mutant peptide burden, limiting conclusions about its predictive contribution beyond candidate availability. These observations highlight the importance of repertoire sampling, neoantigen candidate availability, score calibration, and the definition of preferential mutant-antigen recognition, as well as the need for independent clinical validation and direct measurements of antigen-specific T-cell activity. Similarly, longitudinal changes in repertoire-conditioned recognition scores and TCR clonotype frequencies should not be interpreted as direct evidence of vaccine-specific or tumor-specific recognition, as repertoire remodeling may also reflect pre-existing immune responses, epitope spreading, subsequent therapies, or sampling variation. Future studies integrating longitudinal tumor sequencing, antigen-presentation measurements, paired TCR repertoires, and functional recognition assays will be essential to determine whether predicted recognition potential corresponds to antigen-specific immune responses and to investigate its relationship with evolving tumor antigen landscapes and potential immunoediting.

Several limitations remain. Public TCR–pMHC datasets are sparse and compositionally biased, contributing to weaker generalization for entirely unseen epitopes and HLA backgrounds. Negative examples are often computationally generated or incompletely characterized, which may introduce label noise and dataset-specific shortcuts. Recent independent functional validation studies have also raised concerns about the reliability of reported TCR–pMHC interactions, with a substantial fraction of evaluated pairs failing to demonstrate the expected recognition, further underscoring the importance of carefully curated training data^29^. NetImmuno also remains sequence-based and does not explicitly incorporate three-dimensional structural information during inference. In addition, NetImmuno does not explicitly represent post-translational modifications, such as peptide phosphorylation, which can alter antigen presentation and TCR recognition even when the underlying amino-acid sequence remains unchanged. Extending the framework to modified peptides will require appropriate molecular representations and modification-specific TCR–pMHC interaction data^41, 42^. The external repertoire analyses relied in several cases on disease-matched or reference repertoires rather than experimentally cognate TCRs, limiting their interpretation as patient-specific recognition. Although the expanded clinical analyses included multiple independent cohorts, cohort sizes, outcome definitions, and available repertoire information varied, and the observed associations do not establish prospective clinical predictive utility. Longitudinal bulk TCR data further lack direct peptide-level receptor assignments, limiting interpretation of repertoire remodeling as antigen-specific expansion. In addition, our neoantigen analyses did not account for tumor-specific HLA loss of heterozygosity or allele-specific HLA expression, and detectable source-gene expression does not necessarily establish expression of the mutant allele, potentially limiting the interpretation of predicted neoantigen presentation and recognition. Finally, comparisons with general-purpose interaction models such as MINT and ReCLIP remain indirect because these approaches were trained and evaluated under different objectives, datasets, and task formulations.

Future work could extend NetImmuno along both representational and translational directions. Broader interaction-aware pretraining, residue-centered partner conditioning, and structure-based regularization may improve transfer to unseen molecular contexts while preserving sequence-only inference. At the patient level, integrating recognition predictions with antigen processing, peptide abundance, HLA expression, clonality, single-cell T cell states, spatial organization, and longitudinal repertoire dynamics may provide a more complete representation of tumor–immune interactions. Future longitudinal applications could also integrate pretreatment and post-treatment tumor sequencing, neoantigen presentation profiles, and TCR repertoires to investigate potential tumor immunoediting. In particular, future studies could investigate whether baseline repertoire-conditioned recognition predictions are associated with subsequent changes in tumor neoantigen composition and potential immune-mediated selection. However, the current analysis does not directly establish this relationship, and distinguishing immune-mediated selection from other causes of neoantigen loss would require additional longitudinal and functional evidence.

In summary, NetImmuno advances TCR–pMHC modeling from sequence-level specificity classification toward a residue-resolved representation of immune recognition. By linking antigen-presentation pretraining with explicit interaction modeling, the framework connects predictive performance with structural interpretation, mutation-sensitive analysis, repertoire-conditioned neoantigen prioritization, and longitudinal immune-repertoire analysis. Rather than serving solely as another TCR–pMHC classifier, NetImmuno provides a computational framework for interrogating how molecular compatibility between TCRs and pMHCs shapes antigen recognition across molecular and functional contexts.

## Acknowledgments

The work was supported by NIH grants R35GM133658 (to S.Y.), R35GM137836 (to N.S.), and R35GM128625 (to J.I.F.B.). S.Y. is an Affiliate Member of the NHGRI IGVF (Impact of Genomic Variation on Function) Consortium, a Partner Member of the NHGRI GREGoR (Genomics Research to Elucidate the Genetics of Rare diseases) Consortium, and an Associate Member of the NCI Cancer Systems Biology Consortium (CSBC). S.G.E. would like to acknowledge the Dan L Duncan Comprehensive Cancer Center grant P30CA125123.

## Author contributions

S.Y., G.Z. and N.S. conceived the study. G.Z. conducted most of the computational modeling and analyses, with input from C.D., S.R., C.C., Y.D., H.C., N.S., T.W. and S.Y.. N.A.V., E.W., J.H.H., S.G.E., J.I.F.B., L.P., and S.C. provided intellectual input and constructive feedback. S.Y. provided supervision throughout the course of the study. G.Z., N.S. and S.Y. wrote the manuscript with input from H.C., L.P., S.C., T.W., and J.I.F.B. All authors read and approved the manuscript.

## Methods

### Input Representation

Each input sample consists of a peptide sequence, an MHC pseudo-sequence, and a TCR sequence. The MHC pseudo-sequence representation was inspired by NetMHCpan-style peptide–MHC binding models, which use selected polymorphic MHC residues near the peptide-binding groove to represent allele-specific binding preferences^43^. When paired TCR chains were available, TCRα and TCRβ sequences were used jointly. All amino acid sequences were converted to uppercase, non-amino-acid separators were removed, and residues were mapped to a vocabulary containing the 20 canonical amino acids and an unknown residue token X. Unknown or ambiguous residues were mapped to X.

For the pMHC branch, the MHC pseudo-sequence and peptide sequence were concatenated as separate chains. In the default configuration, the MHC pseudo-sequence length was fixed to 34 residues and the peptide length was fixed to 15 residues, giving a total pMHC length of

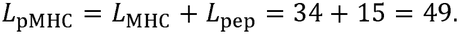

For the TCR branch, TCRα and TCRβ sequences were truncated to fixed maximum lengths before concatenation. In the default configuration, the TCRα maximum length is 22 residues and the TCRβ maximum length is 26 residues, giving

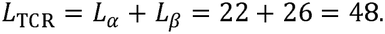

The total interaction grid length is therefore

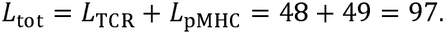

### Residue Embedding

Each residue was first represented by a one-hot vector. Let *x*_*i*_ denote the amino acid identity at residue position *i*. The one-hot vector was projected into a continuous embedding space using a learnable linear projection:

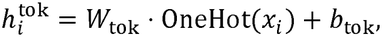

where 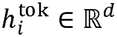, and *d* is the residue embedding dimension. In the default configuration, *d*= 16. To preserve residue order and chain identity, positional embeddings and chain embeddings were added to the token embeddings^44^. For a sequence of length *L*, the final single-residue representation is

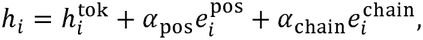

where 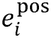 is the positional embedding,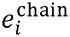 is the chain embedding, and *α*_pos_and *α*_chain_ are learnable scalar weights. The resulting representation is then normalized using layer normalization^45^:

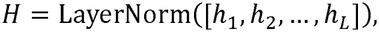

where

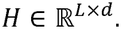

For the pMHC branch, chain embeddings distinguish MHC and peptide residues. For the TCR branch, chain embeddings distinguish TCRα and TCRβ residues.

### Single-to-Pair Transformation

To explicitly model residue–residue relationships, the single-residue representation was converted into a pairwise representation. Given

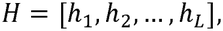

we projected each residue into two pairwise feature spaces:

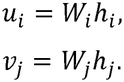

For each residue pair (*i,j*), an initial pairwise representation was constructed using an outer-product-style interaction and a learned pairwise mixing function:

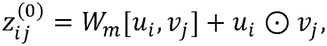

where [*u*_*i*_, *ν*_*j*_]denotes concatenation, ⊙denotes element-wise multiplication, and

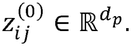

The full initial pairwise tensor is therefore

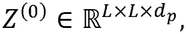

where *d*_*p*_ is the pairwise channel dimension. In the default configuration, *d*_*p*_= 32.

### pMHC Encoder

The pMHC encoder received the concatenated MHC pseudo-sequence and peptide sequence and produced a pairwise peptide–MHC representation. After one-hot encoding, residue projection, positional embedding, chain embedding, and layer normalization, the model applied the single-to-pair transformation to construct an initial pMHC pairwise map:

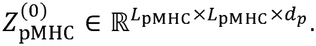

This pairwise map was then processed by a U-Net-style pair encoder^46^. The encoder contained residual convolutional blocks^47^, a downsampling path, an axial multi-head attention bottleneck, and an upsampling path with skip connections. The refined pMHC representation is

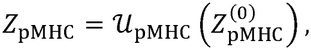

where 𝒰_pMHC_ denotes the pMHC pair encoder.

During pMHC pretraining, this representation was passed to a prediction head to estimate peptide–MHC binding probability. After pretraining, the pMHC encoder weights were transferred to the downstream TCR–pMHC recognition model.

### TCR Encoder

The TCR encoder followed the same general pairwise representation strategy as the pMHC encoder, but operated on TCRα and TCRβ sequences. After sequence cleaning and truncation, the two chains were concatenated and encoded using one-hot residue vectors. Token embeddings, positional embeddings, and chain embeddings were combined and normalized to produce the TCR single-residue representation:

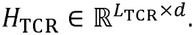

The single-to-pair transformation then constructed the initial TCR pairwise map:

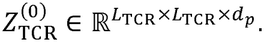

This map was refined using a U-Net-style pair encoder with residual blocks, downsampling, axial attention bottleneck layers, and upsampling:

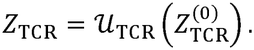

The resulting tensor *Z*_TCR_represented residue-level intra-TCR dependencies and provided the TCR-side pairwise representation for downstream interaction modeling.

### TCR–pMHC Interaction Module

To combine TCR and pMHC information, the model first cropped or padded the TCR and pMHC pairwise tensors to fixed lengths. The two pairwise maps were then assembled into a full interaction grid by block-diagonal concatenation:

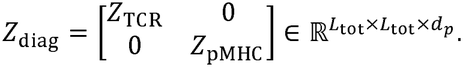

This construction preserved the internal pairwise structure of the TCR and pMHC branches while placing both molecules into a shared residue-level grid.

To initialize cross-molecular information between TCR and pMHC residues, the model optionally added off-diagonal interaction seeds. Diagonal features from the TCR and pMHC pairwise blocks were first extracted as residue-level surrogates:

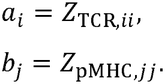

These features were projected into a shared seed space:

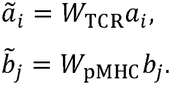

A cross-interaction score was then computed by a scaled dot product^44^:

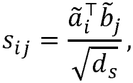

where *d*_*s*_ is the off-diagonal seed dimension. The score was projected back to the pairwise feature dimension and inserted into the off-diagonal TCR–pMHC blocks:

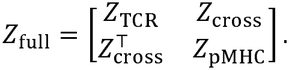

The final full interaction tensor was therefore

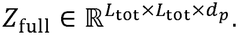

### Interaction Refinement

The full TCR–pMHC interaction tensor was refined using another U-Net-style pair encoder. This module operated on the complete interaction grid and enabled information propagation within and across the TCR and pMHC regions. The refinement module consists of residual convolutional blocks, downsampling layers, axial multi-head attention bottleneck layers, and upsampling layers with skip connections.

The refined interaction representation is

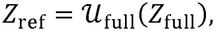

where

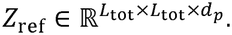

This representation was intended to capture both intra-molecular structure and cross-molecular compatibility between TCR and pMHC residues.

### Prediction Head

The refined interaction representation was passed to a convolutional prediction head. The tensor was first rearranged into channel-first format and processed by convolutional layers^48^:

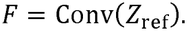

The resulting feature map was flattened rather than pooled:

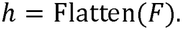

A feedforward network then mapped the flattened representation to a scalar logit:

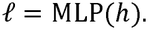

The predicted binding probability was obtained by applying a sigmoid function:

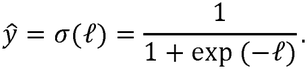

Here, ŷ ∈[0,1] represents the predicted probability that the input TCR recognizes the corresponding pMHC complex.

### pMHC Encoder Pretraining and TCR–pMHC Model Training

The pMHC encoder was first pretrained on peptide–MHC binding data to learn peptide–MHC interaction representations before full TCR–pMHC recognition training. Each pretraining sample consisted of an MHC pseudo-sequence *m*_*i*_, a peptide sequence *p*_*i*_, and a continuous binding affinity target 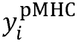, denoted as 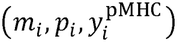. Experimentally measured IC50 values (in nM) were transformed into normalized targets using

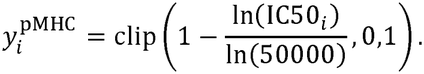

The pMHC encoder produced a pairwise peptide–MHC representation, which was passed to a prediction head to output a normalized binding score 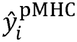. Eluted-ligand and decoy examples were represented using the numerical targets provided in the assembled training dataset. All training targets were mapped to the interval [0, 1].

The pMHC pretraining stage was optimized using mean squared error on normalized continuous binding targets:

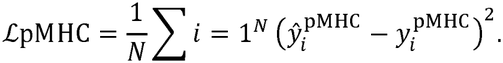

After pretraining, the learned pMHC encoder weights were transferred to the full TCR–pMHC prediction model. For TCR–pMHC recognition training, each sample consisted of a peptide sequence *p*_*i*_, an MHC pseudo-sequence *m*_*i*_, a TCRα sequence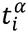, a TCRβ sequence 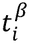, and a binary interaction label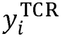, denoted as 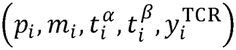 The downstream training dataset comprised paired TCRαβ and TCRβ-only records. When both chains were available, their corresponding sequences were used as model inputs. For TCRβ-only records, the missing TCRα sequence was represented using padding, without imputing an α-chain or introducing an artificial αβ pairing.

The downstream TCR–pMHC training stage used binary cross-entropy with logits for binary interaction labels:

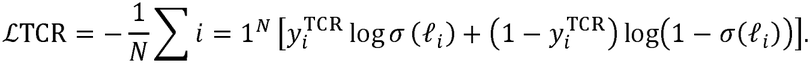

Here, σ denotes the sigmoid function, *l*_*i*_ is the predicted TCR–pMHC interaction logit, and 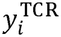 is the binary interaction label.

Unlike peptide–MHC binding affinity data, which provided continuous quantitative measurements, large-scale TCR–pMHC datasets primarily contained qualitative recognition annotations obtained through experimental approaches such as pMHC multimer staining and functional assays. Accordingly, the downstream training data derived were represented using binary interaction labels (0 or 1), rather than continuous binding affinity values.

During downstream training, the pretrained pMHC encoder was frozen to preserve the learned peptide–MHC representation. The TCR encoder, interaction refinement module, and prediction head were trained with larger learning rates to adapt the model for TCR–pMHC recognition. Model parameters were optimized using AdamW, with weight decay, gradient clipping, and learning-rate warmup applied to improve training stability. When the pMHC encoder was frozen, its parameters were excluded from optimization.

### Evaluation Metrics

Model performance was evaluated using standard binary classification metrics. Because TCR–pMHC interaction datasets are often imbalanced, area under the precision–recall curve (AUPRC) was used as a primary metric. Let *p*(*r*)denote precision as a function of recall *r*. AUPRC is defined as

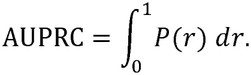

In practice, AUPRC was computed numerically from the precision–recall curve over different classification thresholds. Precision and recall are defined as

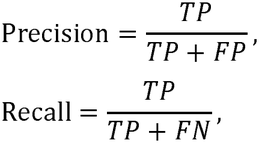

where *TP, FP*, and *FN* denote true positives, false positives, and false negatives, respectively.

We also reported the area under the receiver operating characteristic curve (AUROC). Let TPR(*t*) and FPR(*t*) denote the true positive rate and false positive rate at threshold *t*. They are defined as

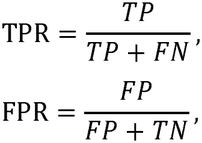

where *TN* denotes true negatives. AUROC is defined as the area under the ROC curve:

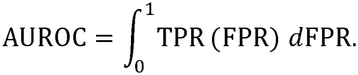

For threshold-based evaluation, predicted probabilities were converted into binary labels using a decision threshold. Accuracy and F1 score were computed as

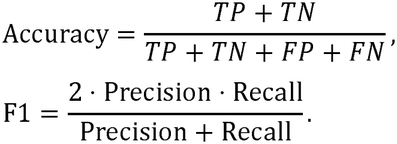

Together, AUPRC evaluates model performance under class imbalance by emphasizing precision among predicted binders, whereas AUROC measures the overall ability of the model to rank positive interactions above negative interactions across thresholds.

### Model training

NetImmuno was trained using a two-stage strategy. In the first stage, the peptide–MHC encoder was pretrained on peptide–MHC binding data to learn antigen-presentation representations before downstream TCR–pMHC recognition training. The pretraining dataset included both mass spectrometry–identified eluted ligands and quantitative binding affinity measurements, together with decoy peptides, and was restricted to MHC class I molecules. Additional dataset information is summarized in **Supplementary Table 1**. During this pretraining stage, each input consisted of an MHC pseudo-sequence, a peptide sequence, and a normalized numerical target derived from peptide–MHC binding affinity measurements or eluted-ligand annotations. The pMHC encoder produced a pairwise peptide–MHC representation, which was passed to a prediction head to estimate a normalized binding score. The model was optimized using mean squared error loss. Pretraining was performed for 160 epochs with a batch size of 256, a base learning rate of 4 × 10^−3^, weight decay of 0.01, and gradient clipping with a maximum norm of 1.0. Training used a fixed random seed of 42.

In the second stage, the pretrained pMHC encoder was transferred to the full TCR–pMHC recognition model. Downstream TCR–pMHC training used paired TCR–pMHC examples derived from VDJdb^49^ together with training data from PISTE-UniPep^24^. When both chains were available, their corresponding sequences were used as model inputs. For TCRβ-only records, the missing TCRα sequence was represented using padding, without imputing an α-chain or introducing an artificial αβ pairing. For VDJdb-based training, negative samples were generated by random shuffling, using a positive-to-negative ratio of 1:5. Each downstream training sample consisted of a peptide sequence, an MHC pseudo-sequence, TCR sequence information, and a binary TCR–pMHC interaction label. During downstream training, the pretrained pMHC encoder was frozen to preserve the learned peptide–MHC representations, and its parameters were excluded from optimization. The TCR encoder, interaction refinement module, and prediction head were trained to adapt the model for TCR–pMHC recognition. Specifically, downstream training was performed for 90 epochs with a batch size of 256. The trainable components were optimized with a learning rate of 1 × 10^−^□, a weight decay of 0.01, and gradient clipping with a maximum norm of 1.0. The same random seed of 42 was used for reproducibility.

Both stages used AdamW optimization. Data loading was performed with four worker processes, pinned memory, and persistent workers enabled to improve training efficiency. This two-stage training strategy allowed NetImmuno to first learn generalizable peptide–MHC presentation features and then adapt these representations to the downstream task of TCR–pMHC recognition.

### Benchmark Evaluation

We evaluated NetImmuno on multiple TCR–pMHC benchmark datasets, including IMMREP23^50^, PISTE^24^, IMMREP22^51^ and the unseen dataset from Yanping Lu et al^52^. Each dataset was formatted into a unified input structure containing peptide sequence, MHC information, TCR sequence information, and binary interaction labels. Model performance was assessed using PR-AUC and ROC-AUC, with PR-AUC used as the primary metric because TCR–pMHC datasets are often class-imbalanced. NetImmuno was compared with available baseline methods, including pMTnet^22^, PISTE^24^, ERGO-II^16^, and epiTCR-BH^23^ where applicable. Precision–recall and ROC curves were generated for each dataset using prediction scores and binary labels.

To assess the independence of benchmark evaluation from downstream training, we audited the training and evaluation datasets for record overlap before model assessment. No overlapping records were identified between the downstream training datasets and the benchmark evaluation datasets. In particular, the PISTE-UniPep dataset used for training was independent of the PISTE benchmark used for evaluation, with no overlapping records identified.

For peptide–MHC binding evaluation, we additionally compared the pMHC prediction component with existing MHC binding and immunogenicity predictors under universal and strict-overlap settings, as described in the **Supplementary Materials**.

### Unseen Generalization Evaluation

To evaluate NetImmuno’s ability to generalize to TCR sequences, peptide epitopes, HLA alleles, and TCR–epitope combinations not represented in the corresponding training splits, we constructed four group-disjoint evaluation settings: unseen TCR, unseen epitope, unseen HLA, and unseen TCR–epitope combination. Five folds were evaluated for unseen TCR, unseen epitope, and unseen TCR–epitope combinations, whereas one fixed unseen-HLA fold was used because of strong group imbalance. For the unseen-combination setting, the exact TCR–epitope interaction was absent from training while both the TCR and epitope were individually represented in the training set. The pretrained pMHC encoder was retained and frozen, and the remaining model components were trained independently for each fold. Models were selected according to validation PR-AUC and subsequently evaluated on the corresponding held-out test sets. PR-AUC was used as the primary metric and ROC-AUC as a complementary metric. Because pMHC pretraining was retained, unseen epitope and HLA refer specifically to identities absent from downstream TCR–pMHC training.

### Ablation Analysis of pMHC and TCR Encoders

To assess the contribution of the pMHC and TCR encoders to NetImmuno, we performed a focused ablation analysis using three model variants: the full NetImmuno model, a model with a randomly initialized and frozen pMHC encoder, and a model with a randomly initialized and frozen TCR encoder. The random-frozen controls preserved the original encoder dimensions and downstream interaction and classification architecture, thereby isolating the contribution of the learned representation from each encoder. All variants used the same data split, interaction-grid construction, classifier head, optimization settings, and checkpoint-selection procedure. Models were selected according to validation PR-AUC, and performance was summarized across independent training seeds using PR-AUC and ROC-AUC.

### *In Silico* Mutation Analysis

To assess residue-level contributions to predicted TCR–pMHC recognition, we performed *in silico* alanine scanning mutagenesis using structurally characterized MHC class I TCR–pMHC complexes collected from the TCR3d database^53^. TCR3d provides curated experimentally determined TCR and TCR–pMHC complex structures from the Protein Data Bank, including antigen-recognition and interface annotations. The PDB structures used for this alanine-scanning analysis are listed in **Supplementary Table 5**. For each TCR–pMHC complex, alanine scanning was applied separately to the TCR CDR3β and peptide sequences. At each position, the original residue was replaced with alanine, and NetImmuno was used to predict the binding probability of the mutated input. The mutation effect was quantified as ΔProbability = Probability (WT) – Probability (mutant), where a positive value indicates reduced predicted binding after alanine substitution. Mutation effects were summarized by residue position and original amino acid type for both CDR3β and peptide residues.

### Neoantigen recognition and clinical cohort analyses

NetImmuno was evaluated across independent neoantigen datasets and patient-level clinical applications. External neoantigen analyses used experimentally evaluated peptide–HLA candidates from the TESLA^31^ melanoma validation cohort and the prospective NSCLC application of the EDGE study^32^. For each peptide–HLA candidate, the pretrained pMHC prediction branch provided a peptide–MHC score. Separately, the complete NetImmuno TCR–pMHC model was used to evaluate the same candidate against individual TCRs from an independent, disease-matched reference repertoire. These TCR repertoires were not derived from the patients in the TESLA or EDGE evaluation cohorts, and the receptors were not experimentally established as cognate to the evaluated peptide–HLA candidates. The resulting predictions were aggregated using dataset-specific procedures to obtain candidate-level repertoire-conditioned recognition scores. The pMHC and repertoire-conditioned scores were evaluated individually and in combination without optimizing model parameters using external outcome labels.

To investigate patient-level clinical associations, NetImmuno was applied to the Rizvi NSCLC^33^, Nathanson melanoma^34^, Van Allen melanoma^35^, and Nivolumab Evolution^37^ melanoma cohorts. For the first three cohorts, patient-level pMHC Score and Recognition Score were calculated by aggregating predictions across patient-specific neoantigen candidates, with Recognition Score incorporating independent disease-matched reference TCR repertoires. Clinical response was assessed by comparing scores between responders and non-responders. In the Nivolumab Evolution cohort, patient-matched pretreatment CDR3β repertoires were evaluated against mutant peptide–HLA candidates and their matched wild-type counterparts. Two measures were calculated: Immunogenic Neoantigen Load (INAL), defined as the number of unique mutant peptide sequences with at least one predicted mutant-preferential TCR interaction, and mutant-preferring TCR clonotype count, defined as the number of unique CDR3β clonotypes exhibiting at least one such predicted preference. Associations with clinical response, progression-free survival (PFS), and overall survival (OS) were evaluated. Survival associations were additionally assessed using patient-level pMHC Score and Recognition Score in the Nathanson and Rizvi cohorts. Cohort sizes varied according to the availability of evaluable clinical endpoints and required prediction data.

We additionally examined repertoire-conditioned recognition in an independent glioblastoma neoantigen vaccine cohort^36^. Patient-level recognition scores were aggregated from candidate-level predictions against available paired TCRαβ repertoires. Patient-specific repertoires were used for Patients 7 and 8, whereas a pooled reference repertoire was used for Patients 1–6. Associations with OS and PFS were evaluated using Pearson correlation.

Detailed information on dataset provenance, TCR repertoire construction, peptide–HLA processing, score aggregation, clinical response definitions, mutant-associated recognition measures, survival endpoints, and statistical analyses is provided in the **Supplementary Materials**.

### Longitudinal TCR repertoire analysis in the melanoma neoantigen vaccine cohort

Longitudinal repertoire dynamics were analyzed in the personalized melanoma neoantigen vaccine cohort originally reported by Ott et al^39^. and followed longitudinally by Hu et al^38^. Patient-specific HLA-I peptide candidates with published week-16 CD8 IFN-γ ELISpot annotations, and the corresponding longitudinal bulk TCR repertoires, were obtained from the follow-up study. Because the longitudinal tables are unpaired bulk-chain data, only productive TRB clonotypes and their CDR3β amino-acid sequences were used; CDR3α sequences were neither inferred nor paired with TRB sequences.

For each patient, every eligible peptide–HLA candidate was scored with NetImmuno against that patient’s longitudinal CDR3β clonotypes. Candidate-level scores were weighted by the observed clonotype frequency at each sampling time, expressed relative to the pre-vaccination value, and summarized according to the published week-16 ELISpot annotation. Repertoire sequence composition was described separately by quantifying the repertoire frequency carried by the five top-ranked four-residue CDR3β motif families. These were the highest-ranked motifs from a preceding exploratory enrichment analysis of this same cohort, which compared ELISpot-positive with ELISpot-negative candidates across the top expanding clonotypes per candidate; they were not prospectively specified and were not validated in an independent cohort. These are repertoire-conditioned, descriptive analyses: bulk clonotypes were not experimentally assigned as cognate receptors for individual candidates, missing time points were not imputed, and no significance test was applied. Full details are given in the **Supplementary Materials**.

### Statistical analysis and multiple-testing correction

For analyses involving multiple clinical endpoints, cohorts or candidate comparisons, P values were adjusted for multiple testing using Benjamini–Hochberg correction. Adjusted P values are reported in the corresponding main-text figures, figure legends and Supplementary Tables. Unless otherwise specified, tests were two-sided.

## Data Availability

Details of the datasets used for training, validation, and independent evaluation of NetImmuno, including sample sizes and their roles in the machine-learning workflow, are provided in the Supplementary Information.

## Code Availability

The source code, processed training and testing datasets, and usage documentation are publicly available through the https://github.com/Stephen-Yi-Laboratory/NetImmuno.

