## Supplementary material for "NetImmuno enables residue-resolved prediction of T-cell recognition": Supplmentary Information

### Supplementary Methods

#### MHC Binding Predictor Benchmark

We evaluated NetImmuno against existing MHC binding and immunogenicity prediction methods across two benchmark datasets. In the IEDB-derived peptide–MHC benchmark dataset[1], NetImmuno was compared with classical and widely used MHC-binding predictors, including NetMHCpan[2-4], SMM[5], ANN[6], ARB[7], SMMPMBEC[8], IEDB Consensus[9], NetMHCcons[10], PickPocket[11], MHCflurry[12], and SWING[13]. In the ConvNeXt-MHC MHC-binding benchmark dataset[14], NetImmuno was compared with the methods reported in that benchmark, including CapsNet[15], MHCflurry[12], PickPocket[11], DeepHLApan[16], and SWING[13]. Performance was assessed using ROC-AUC and PR-AUC to evaluate both overall discrimination and performance under class-imbalanced settings.

Experimental measurement values were converted into binary binder/non-binder labels. Values already encoded as 0 or 1 were kept unchanged. For continuous measurement values, each value $v$ was transformed as:

$$y = 1 - \frac{\log(v)}{\log(50000)}$$

Because different predictors report scores with different orientations, prediction scores were standardized so that larger values always indicate stronger predicted binding. For IC50-like predictors, where lower predicted values indicate stronger binding, scores were multiplied by $-1$ before evaluation. Scores from predictors already following the higher-is-better convention were used directly.

We performed two complementary evaluations. In the universal setting, all peptide–MHC pairs with valid labels were retained, and missing prediction scores were filled with $-1$ before score orientation. This setting maximizes dataset coverage while allowing comparison across predictors with different score availability. In the strict-overlap setting, we retained only peptide–MHC pairs for which all usable predictors had valid prediction scores. Prediction columns that were entirely missing were excluded before constructing the strict-overlap subset to avoid reducing the overlap size to zero.

For each predictor and each evaluation setting, we computed receiver operating characteristic area under the curve (ROC-AUC) and precision–recall area under the curve (PR-AUC) using scikit-learn. ROC and precision–recall curves were generated for both the universal and strict-overlap settings.

#### Computational peptide mutagenesis and MHC class I anchor-residue analysis

To evaluate whether the pretrained NetImmuno peptide–MHC (pMHC) branch captured established MHC class I peptide-binding preferences, we performed systematic *in silico* amino-acid substitution analysis using experimentally identified MHC class I ligands from the MHC Motif Atlas [17]. Six HLA class I alleles were selected to represent distinct peptide-binding preferences: HLA-A*02:01, HLA-B*07:02, HLA-B*57:01, HLA-B*27:05, HLA-B*27:09, and HLA-B*44:02. For each allele, experimentally observed ligands were deduplicated and restricted to nine-residue peptides containing only canonical amino acids. Fifty peptides were randomly selected without replacement using a fixed seed of 42.

To assess overlap with the pMHC pretraining dataset, reference peptides were compared with the complete pretraining corpus using the combination of peptide sequence and 34-residue HLA pseudosequences. For five alleles, reference peptides were selected from peptide–HLA combinations absent from the pretraining corpus. No non-overlapping reference ligands were available for HLA-B*27:09; therefore, its 50 peptides were selected from the full MHC Motif Atlas ligand collection. The HLA-B*27:09 results were consequently interpreted as in-sample analyses.

For each reference peptide, all nine positions were systematically substituted with each of the 20 canonical amino acids, including the original residue. Mutated peptides were evaluated using the pretrained pMHC prediction branch without updating model parameters. HLA alleles were represented by 34-residue pseudosequences, and nine-residue peptides were padded to the model's fixed input length of 15 residues. The prediction branch generated scores between 0 and 1. In total, 108,000 substitution scores were obtained across the six alleles, including matched-HLA and mismatched-HLA evaluations.

Position-specific substitution sensitivity was calculated as the difference between the maximum and minimum predicted scores across the 20 amino-acid substitutions at each peptide position. This score range was first calculated for each individual peptide and then averaged across the 50 reference peptides for each HLA allele and position.

To evaluate allele-specific amino-acid preferences, the predicted score for each substituted amino acid was averaged across the 50 reference peptides at each position. Experimental position-frequency matrices were calculated from all unique canonical nine-residue ligands available for each corresponding allele in the MHC Motif Atlas. Agreement between model-derived amino-acid preferences and experimentally observed ligand frequencies was quantified using Spearman rank correlation across the 20 amino acids at each position, with average ranks assigned to tied values.

As a computational control, the same reference peptides and substitutions were rescored using mismatched HLA pseudosequences. The mismatched pairings were HLA-A*02:01 to B*07:02, B*07:02 to A*02:01, B*57:01 to A*02:01, B*27:05 to B*44:02, B*27:09 to B*44:02, and B*44:02 to B*27:05. Identical scoring and aggregation procedures were applied to matched and mismatched conditions. Because MHC class I molecules generally share primary anchor positions at P2 and the peptide C terminus, these controls were used to examine HLA-dependent differences in substitution sensitivity rather than to independently validate anchor-position specificity.

The experimental ligand motifs were derived from datasets that partially overlapped with the pMHC pretraining corpus. Accordingly, this analysis was interpreted as a consistency assessment of established peptide-binding preferences rather than a fully independent external validation.

#### HLA-B*44 micropolymorphism analysis

To examine the sensitivity of NetImmuno predictions to HLA subtype variation, we analyzed experimentally characterized TCR–pMHC interactions involving the LC13 TCR[18], two peptide ligands (EEYLQAFTY and EEYLKAWTF), and three closely related HLA-B*44 subtypes: HLA-B*44:02, HLA-B*44:03, and HLA-B*44:05. Experimental TCR–pMHC binding affinities were obtained from published surface plasmon resonance measurements[18, 19].

The three HLA subtypes differ at positions 116 and 156. HLA-B*44:05 contains Y116 and D156, HLA-B*44:02 contains D116 and D156, and HLA-B*44:03 contains D116 and L156. These subtype-specific differences were represented using the corresponding 34-residue HLA pseudosequences.

For each peptide, the LC13 TCR sequence and peptide sequence were held constant while the HLA pseudosequence was varied across the three subtypes. Each TCR–peptide–HLA combination was evaluated using the complete NetImmuno TCR–pMHC recognition model. Recognition predictions were retained as raw model logits, with higher values indicating greater predicted recognition.

The corresponding peptide–HLA combinations were independently evaluated using the pretrained pMHC prediction branch without TCR input. The pMHC branch produced bounded peptide–MHC prediction scores between 0 and 1. No model parameters were updated during either analysis.

Predicted subtype rankings from the complete NetImmuno model and the pMHC branch were compared descriptively with experimentally measured TCR–pMHC binding affinities. Lower experimental dissociation constants ($K_D$) indicated stronger binding. Interactions reported as having $K_D$ > 200 µM were treated as measurements beyond the reported binding-detection range rather than exact affinity values.

Because this analysis involved one TCR, two peptides, and three HLA subtypes, the comparisons were intended to illustrate model sensitivity to HLA micropolymorphisms rather than to establish a generalizable relationship between HLA subtype variation and TCR recognition or a specific molecular mechanism.

#### External neoantigen validation

NetImmuno was evaluated in two independent external cancer datasets containing experimentally tested peptide–HLA class I candidates. These analyses were designed to assess whether the frozen pMHC component and repertoire-conditioned TCR recognition scores could provide complementary information for prioritizing experimentally immunogenic or T-cell-responsive candidates. No NetImmuno parameters or decision thresholds were optimized using external outcome labels.

For the TESLA analysis[20], we used the independent melanoma validation cohort reported in Supplementary Table S7 of Wells et al. The cohort contains 310 experimentally tested peptide–HLA class I candidates from three melanoma patients, including four experimentally validated immunogenic candidates. Each candidate was scored using the frozen NetImmuno pMHC model. NetMHCpan-derived peptide–MHC binding affinity was included as an external pMHC baseline.

Because the TESLA validation cohort does not provide a cognate paired TCR sequence for each tested peptide–HLA candidate, repertoire-conditioned TCR analysis was performed using an independent disease-matched melanoma TCR repertoire. Productive TCR sequences were derived from Chiffelle et al.[21], which contains ACT-expanded melanoma tumor-infiltrating lymphocyte repertoires. These receptors were not patient-matched to the TESLA cohort and were not experimentally established as cognate receptors for the TESLA peptide–HLA candidates. Accordingly, this analysis was interpreted as an estimate of disease-context repertoire recognition potential rather than direct TCR specificity.

For each TESLA peptide–HLA candidate, NetImmuno TCR–pMHC predictions were generated across the external melanoma repertoire. Candidate-level repertoire-conditioned recognition was summarized as the mean of the ten highest TCR recognition scores. The primary combined score was calculated as the equal-weight arithmetic mean of the pMHC score and the repertoire-conditioned score ($0.5 \times \text{pMHC} + 0.5 \times \text{TCR}$). No combination weights were fitted to the TESLA experimental labels. The S7 cohort was analyzed separately from the original TESLA discovery cohort. Because only four S7 candidates were experimentally positive, differences among model components were treated as exploratory and interpreted descriptively.

For the EDGE analysis[22], we used the prospective non-small-cell lung cancer application reported by Bulik-Sullivan et al. The analysis was restricted to individually tested peptide–HLA candidates from Supplementary Data 4. Rows without an individual peptide-level response measurement were excluded from the primary endpoint. The resulting analysis contained 104 exact peptide–HLA candidates from seven patients, including eight candidates with experimentally detected CD8 T-cell responses.

For each EDGE candidate, the exact published peptide sequence and the reported most-probable HLA-I restriction were retained. No alternative peptide registers were generated for the prospective endpoint, and no NetImmuno score threshold was applied before TCR analysis. Each candidate was first scored using the frozen NetImmuno pMHC model.

Repertoire-conditioned TCR analysis was then performed using an independent disease-matched NSCLC tumor-region repertoire derived from Pai et al.[23]. The primary EDGE TCR analysis used same-cell paired TCRαβ sequences. The external repertoire contained 51,535 paired αβ clonotypes. These receptors were not patient-matched to the EDGE cohort and were not experimentally established as cognate receptors for individual EDGE peptide–HLA candidates.

For each EDGE peptide–HLA candidate, NetImmuno TCR–pMHC predictions were generated across the external paired αβ repertoire. The prespecified candidate-level TCR endpoint was the mean of the ten highest TCR logits across the repertoire. The primary integrated score was calculated as the mean of the percentile ranks of the pMHC score and the paired-TCR score. Alternative score-integration strategies, including standardized-score averaging and multiplicative integration, were retained as sensitivity analyses.

A TCRβ-only NSCLC tumor-region repertoire containing 60,657 clonotypes was analyzed separately as a chain-composition sensitivity analysis. The paired αβ repertoire was used for the primary EDGE result, whereas the β-only result was retained for supplementary evaluation of the effect of α-chain context on candidate ranking.

The EDGE prospective exact peptide–HLA endpoint was kept separate from the retrospective mutation-level analyses in Supplementary Data 3a and 3b. The retrospective analyses comprised 2,023 mutation-level records from 17 patients, including 26 positive CD8 T-cell responses. These retrospective datasets were used only as supplementary pMHC benchmarks and were not pooled with the prospective exact peptide–HLA endpoint.

Model discrimination was summarized using ROC-AUC, with PR-AUC additionally retained because of the low prevalence of positive candidates. For EDGE, patient-cluster bootstrap resampling was used to account for dependence among peptide candidates from the same patient and to estimate uncertainty for the prespecified comparisons. External outcome labels were not used to tune NetImmuno parameters or to select model checkpoints.

#### TESLA comparison with agretopicity and foreignness.

To further evaluate neoantigen prioritization, we compared the NetImmuno combined score with agretopicity and foreignness values reported in TESLA Supplementary Table S7[20]. The analysis included 310 experimentally tested peptide–HLA candidates from three melanoma patients, including four validated immunogenic candidates. Agretopicity was oriented such that lower values indicated greater predicted immunogenicity, whereas higher foreignness values indicated greater predicted immunogenicity. For performance evaluation, agretopicity scores were transformed as −log10(agretopicity), and foreignness scores as log10(foreignness), such that higher transformed scores indicated stronger predicted immunogenicity.

ROC-AUC and PR-AUC were calculated using the published experimental immunogenicity labels, with PR-AUC computed as average precision using scikit-learn. Candidate recovery was additionally evaluated among the top 20 ranked predictions. Agretopicity values were unavailable for three candidates, which were excluded from the agretopicity evaluation, leaving 307 candidates with all four positive labels retained. NetImmuno and foreignness were evaluated on all 310 candidates. No scoring parameters or thresholds were adjusted using the TESLA experimental labels. Because only four candidates were experimentally positive, the comparisons were interpreted as exploratory.

#### Patient-level exploratory analysis in the glioblastoma neoantigen vaccine cohort

To assess whether NetImmuno-derived repertoire-conditioned recognition scores were associated with patient-level clinical outcome in an independent setting, we analyzed the personalized glioblastoma neoantigen vaccine cohort reported by Keskin et al[24]. Eight vaccinated patients were included. Because exact individual progression-free survival (PFS) and overall survival (OS) values were not provided in the publicly available supplementary tables, patient-level survival times were approximately digitized from the published clinical timeline. Accordingly, all survival analyses were considered exploratory.

Published vaccine peptide and HLA-I information were used to construct patient-specific mutant peptide–HLA candidates, which were subsequently evaluated with NetImmuno.

Publicly available paired TCRαβ sequences were available only for Patients 7 and 8. Accordingly, Patient 7 peptide–HLA candidates were evaluated using the paired TCR repertoire derived from Patient 7, whereas Patient 8 candidates were evaluated using the paired TCR repertoire derived from Patient 8. For Patients 1–6, for whom comparable patient-specific paired TCR repertoires were not publicly available, candidates were evaluated against a pooled reference repertoire constructed from the available paired TCRs from Patients 7 and 8. Scores for Patients 1–6 were therefore interpreted as GBM-reference-repertoire-conditioned recognition scores rather than patient-specific TCR predictions.

For each mutant peptide–HLA candidate, NetImmuno TCR–pMHC predictions were generated across the corresponding reference repertoire. The prespecified candidate-level TCR metric was defined as the mean of the top 1% of TCR-binding logits. Patient-level recognition was then summarized as the mean of the three highest candidate-level values for each patient. Associations between the patient-level TCR score and OS or PFS were evaluated descriptively using Pearson correlation.

#### Patient-level clinical response and score-based survival analyses

To investigate associations between NetImmuno-derived predictions and clinical outcomes, we analyzed three independent immune checkpoint blockade cohorts: the Rizvi non-small-cell lung cancer (NSCLC) cohort[25], the Nathanson melanoma cohort[26], and the Van Allen melanoma cohort[27]. Patient-specific mutant peptide–HLA class I candidates and available clinical annotations were obtained from the corresponding published datasets. Two patient-level measures were evaluated separately: the Patient-level pMHC Score, derived from the pretrained peptide–MHC prediction branch, and the Patient-level Recognition Score, derived from the complete NetImmuno TCR–pMHC model.

Because patient-matched TCR repertoires were unavailable for these cohorts, recognition predictions were generated using independent, disease-matched reference TCR repertoires assembled from publicly available sequencing datasets. An NSCLC reference repertoire was used for the Rizvi cohort, whereas a melanoma reference repertoire was used for the Nathanson and Van Allen cohorts. Reference repertoire construction retained up to five of the most abundant productive TCR clonotypes per donor, preserving paired TCRαβ information when available and retaining TCRβ-only records otherwise. Missing TCRα sequences were represented by padding without imputing artificial chain pairings. Clonotypes overlapping the downstream TCR–pMHC training dataset were excluded. The provenance, donor composition, and clonotype counts of the reference repertoires are summarized in **Supplementary Table 1**. These reference receptors were not patient-matched to the evaluated clinical cohorts and were not experimentally established as cognate to their neoantigen candidates.

For each patient (i), let $\mathcal{M}_i$ denote the set of $N_i$ patient-specific mutant peptide–HLA candidates. For candidate $j \in \mathcal{M}i$*, the pretrained pMHC branch produced a prediction score* $p_{ij} \in [0,1]$. The Patient-level pMHC Score was defined as the arithmetic mean of the highest 20 candidate-level pMHC scores:

$$S_i^{\mathrm{pMHC}} = \frac{1}{K_i} \sum_{j \in \mathrm{Top}_{K_i}(\mathcal{M}_i; p)} p_{ij}, \quad K_i = \min(20, N_i).$$

Here, $\mathrm{Top}_{K_i}(\mathcal{M}_i; p)$ denotes the indices of the $K_i$ candidates with the highest pMHC scores. When fewer than 20 candidates were available, all eligible candidates were included.

For repertoire-conditioned recognition, let $\mathcal{C}_{d(i)}$ *denote the disease-matched reference TCR repertoire assigned to* patient (i)*, and let* $r_{ijc} \in [0,1]$ denote the recognition probability predicted by the complete NetImmuno model for candidate (j) and reference TCR clonotype (c). Candidate-level repertoire-conditioned recognition was calculated by averaging the ten highest predicted probabilities across the corresponding reference repertoire:

$$R_{ij} = \frac{1}{k_i} \sum_{c \in \mathrm{Top}_{k_i}(\mathcal{C}_{d(i)}; r_{ij})} r_{ijc}\,, \qquad k_i = \min\left(10, \left|\mathcal{C}_{d(i)}\right|\right).$$

The Patient-level Recognition Score was subsequently defined as the arithmetic mean of the highest 20 candidate-level repertoire-conditioned recognition values:

$$S_i^{\mathrm{Recognition}} = \frac{1}{K_i} \sum_{j \in \mathrm{Top}_{K_i}(\mathcal{M}_i; R)} R_{ij}.$$

The pMHC and recognition scores were ranked and aggregated independently rather than combined into a single patient-level prediction. This clinical scoring procedure differed from the external EDGE candidate-level validation, which used a separate paired TCRαβ reference repertoire and averaged TCR logits rather than probabilities.

Clinical response analyses included patients with evaluable response annotations and the required prediction data. The Rizvi cohort included 31 patients (14 responders and 17 non-responders), the Nathanson cohort included 64 patients (27 responders and 37 non-responders), and the Van Allen cohort included 105 patients (17 responders and 88 non-responders). Clinical response classifications followed the benefit or response annotations available in the corresponding source datasets. For each cohort, Patient-level pMHC Score and Patient-level Recognition Score were compared between responders and non-responders using two-sided Mann–Whitney U tests. For visualization in Figure 5c, scores were standardized separately within each cohort and metric using a z-score transformation. This transformation preserved patient rankings and therefore did not affect the rank-based statistical comparisons.

Survival associations were evaluated separately in patients with available survival endpoints and prediction data. Overall survival (OS) was analyzed in 64 patients from the Nathanson cohort, whereas progression-free survival (PFS) was analyzed in 34 patients from the Rizvi cohort. For each cohort and score, patients were divided into high- and low-score groups using the cohort-specific median, with scores strictly above the median assigned to the high-score group and the remaining scores assigned to the low-score group. Kaplan–Meier survival curves were estimated for each group, and survival differences were assessed using two-sided log-rank tests. Hazard ratios and 95% confidence intervals were estimated using Cox proportional hazards regression with the corresponding dichotomized score group. The two patient-level scores were evaluated independently. Cohort sizes differed between clinical response and survival analyses according to the availability of evaluable clinical endpoints and required prediction data.

These clinical analyses were exploratory. Neither clinical response annotations nor survival outcomes were used to retrain NetImmuno, optimize prediction aggregation parameters, or select score thresholds.

#### Clinical cohort analysis and mutant-associated recognition measures

NetImmuno was applied to the Nivolumab Evolution melanoma cohort[28]. to investigate associations between predicted mutant-associated TCR recognition and clinical outcomes. The survival analysis included 27 patients with available pretreatment TCR-sequencing data, HLA class I information, patient-specific mutant peptide candidates, matched wild-type peptide counterparts, and evaluable survival endpoints. The mutant peptide candidates were derived from patient-specific neoantigens that became undetectable during treatment. Because these candidates were identified based on their observed longitudinal changes, the analysis was considered retrospective and exploratory.

Patient-specific CDR3β clonotypes were extracted from pretreatment ImmunoSeq TCR-sequencing data. Records with missing or empty amino-acid sequences were excluded. Within each patient, clonotypes were ranked by their observed repertoire frequencies, and the 100 most abundant CDR3β clonotypes were retained. These patient-matched repertoires differed from the independent disease-matched reference repertoires used in the Rizvi, Nathanson, and Van Allen analyses.

Each retained CDR3β clonotype was evaluated against the corresponding patient's mutant peptide–HLA class I candidates and their matched wild-type peptide counterparts under the same HLA restriction. For patient $i$, clonotype $c$, and matched mutant/wild-type peptide–HLA pair $j$, let $P_{icj}^{\mathrm{MT}}$ and $P_{icj}^{\mathrm{WT}}$ denote the recognition probabilities predicted by the complete NetImmuno model for the mutant and wild-type peptide forms, respectively. The mutant-over-wild-type prediction difference was defined as

$$\Delta P_{icj} = P_{icj}^{\mathrm{MT}} - P_{icj}^{\mathrm{WT}}.$$

Mutant-preferential recognition for each TCR–peptide pair was represented by the indicator

$$I_{icj} = \begin{cases} 1, & \Delta P_{icj} > 0, \\ 0, & \Delta P_{icj} \leq 0. \end{cases}$$

A positive difference indicated that the model assigned a higher recognition probability to the mutant peptide than to its matched wild-type counterpart. No additional binding-probability threshold was imposed.

Two complementary patient-level measures were calculated. First, Immunogenic Neoantigen Load (INAL) was defined as the number of distinct mutant peptide amino-acid sequences for which at least one retained CDR3β clonotype exhibited a positive mutant-over-wild-type prediction difference.

Let $\mathcal{U}_i$ denote the set of unique mutant peptide sequences for patient $i$, $\mathcal{C}_i$ the set of retained CDR3β clonotypes, and $\mathcal{J}_i(m)$ the set of matched mutant/wild-type peptide–HLA pairs containing mutant peptide sequence $m$. INAL was calculated as

$$\mathrm{INAL}_i = \left|\{m \in \mathcal{U}_i : \exists\, c \in \mathcal{C}_i,\ \exists\, j \in \mathcal{J}_i(m),\ I_{icj} = 1\}\right|.$$

Mutant peptides were deduplicated by amino-acid sequence rather than by peptide–HLA combination, so a peptide associated with multiple HLA alleles contributed at most once per patient. In the analyzed cohort, this measure was numerically identical to the matched mutant peptide burden in all 27 patients. Therefore, although the operational definition included a predicted mutant-preference criterion, INAL was interpreted as a peptide-level burden measure rather than as evidence of additional neoantigen filtering by NetImmuno.

Second, the Predicted Mutant-preferring TCR Clonotype Count was defined as the number of distinct pretreatment CDR3β clonotypes exhibiting positive mutant-over-wild-type prediction differences for at least one matched peptide pair.

Let $\mathcal{M}_i$ denote the set of eligible matched mutant/wild-type peptide–HLA pairs for patient $i$. The clonotype count was defined as

$$\mathrm{TCRCount}_i = \left|\{c \in \mathcal{C}_i : \exists\, j \in \mathcal{M}_i,\ I_{icj} = 1\}\right|.$$

Each CDR3β clonotype was counted at most once per patient, regardless of the number of mutant peptide pairs satisfying the preferential-recognition criterion. Thus, INAL quantified distinct mutant peptide sequences, whereas the predicted mutant-preferring TCR clonotype count quantified distinct CDR3β clonotypes. Neither measure established experimentally confirmed mutation-specific T-cell recognition.

Clinical response analysis included 26 patients with evaluable response annotations and the required prediction data, comprising 7 responders and 19 non-responders. Response classifications followed the available clinical annotations from the original cohort. INAL and predicted mutant-preferring TCR clonotype count were compared separately between responders and non-responders using two-sided Mann–Whitney U tests. For visualization in Figure 5c, count values were displayed after logarithmic transformation. Because this transformation preserved the ordering of the observed counts, it did not affect the rank-based statistical comparisons.

Progression-free survival (PFS) and overall survival (OS) were evaluated in 27 patients. For each count-based measure, patients were independently stratified into high- and low-count groups using the corresponding cohort mean. For a patient-level count $X_i$, the grouping rule was

$$G_i(X) = \begin{cases} \text{High}, & X_i \geq \overline{X}, \\ \text{Low}, & X_i < \overline{X}. \end{cases}$$

Here, $\overline{X}$ denotes the cohort mean of the respective count measure. Applying this procedure to INAL yielded 5 high-INAL and 22 low-INAL patients. Applying the same procedure independently to the predicted mutant-preferring TCR clonotype count yielded 21 high-count and 6 low-count patients. The corresponding grouping was held fixed across PFS and OS analyses for each measure.

Kaplan–Meier survival curves were estimated for the high- and low-count groups, with differences assessed using two-sided log-rank tests. Hazard ratios and 95% confidence intervals were estimated using Cox proportional hazards regression with the corresponding dichotomized count group. Censored observations were retained in all survival analyses. For visualization, Kaplan–Meier curves were displayed up to the last time point at which at least five patients remained at risk, whereas log-rank tests and Cox regression used the complete available follow-up.

The two count-based measures were evaluated separately without combining them into a single score. These retrospective analyses assessed associations between predicted mutant-associated recognition measures and clinical outcomes but did not establish prospective clinical predictive utility or experimentally confirmed mutant-specific TCR reactivity.

#### Clinical comparator robustness analyses

To assess the robustness of the survival associations observed in the Nivolumab Evolution cohort, additional survival analyses were performed using five comparator measures: mutation load, neoantigen load, neopeptide load, predicted binder burden, and a candidate-derived HAPS-like proxy.

Mutation load was defined as the number of unique nonsynonymous mutations detected for each patient. Neoantigen load was defined as the patient-level number of predicted neoantigens, with one neoantigen entry corresponding to each mutation represented in the clinical annotation. Neopeptide load was defined as the patient-level number of predicted binding 9-mer peptides. Neoantigen load and neopeptide load were obtained from the available cohort annotations and retained as distinct patient-level burden measures.

Predicted binder burden was defined as the number of distinct mutant peptide sequences per patient with a NetImmuno mutant binding probability of at least 0.5. For each patient–mutant-peptide combination, the maximum mutant binding probability was retained across all matched CDR3β clonotypes and HLA alleles. Wild-type peptides were not counted. Mutant peptides were deduplicated by amino-acid sequence rather than by peptide–HLA combination, such that a peptide associated with multiple HLA alleles contributed at most once per patient.

The candidate-derived HAPS-like proxy was constructed from locus-specific HLA allele divergence and mutant peptide burden[29]. For each HLA class I locus $L \in \{A, B, C\}$, the locus-specific score was defined as

$$H_L = d_L \log_{10}(TNB_L + 1),$$

where $d_L$ denotes the mean Grantham distance between the aligned 34-residue MHC pseudosequences of the two observed alleles at locus $L$, and $TNB_L$ denotes the number of distinct mutant peptide sequences whose restricting allele belonged to that locus. The patient-level HAPS-like proxy was calculated as the arithmetic mean of the locus-specific scores across contributing loci. A locus contributed only when exactly two distinct alleles were observed; missing alleles were not imputed. Patients with no contributing locus were excluded from this analysis.

For each comparator, patients were dichotomized using the median among evaluable patients, with values strictly above the median assigned to the high group and all remaining values assigned to the low group. Kaplan–Meier survival curves were estimated for the resulting groups and compared using two-sided log-rank tests. Censored observations were retained, and numbers at risk were reported below the survival curves. These comparator analyses were interpreted as exploratory assessments of survival associations rather than evidence of independent predictive contributions.

#### Longitudinal TCR repertoire analysis in the melanoma neoantigen vaccine cohort

Patient-specific HLA-I peptide candidates and their week-16 CD8 IFN-γ ELISpot annotations were taken from Supplementary Dataset 4a of Hu et al. Candidates were retained when they had both a numeric week-16 annotation and a usable HLA-I pseudo-sequence. Longitudinal repertoire measurements were taken from the bulk TRB table of Supplementary Dataset 8. Only productive TRB clonotypes were used, and the unpaired TRA and TRB tables were not combined.

The union of each patient's longitudinal CDR3β clonotypes was paired with every eligible peptide–HLA candidate from the same patient, and each unique TCRβ–pMHC combination was scored once with NetImmuno. For patient $i$, candidate $j$ and sampling time $t$, the frequency-weighted TCR score was defined as

$$S_{i,j,t} = \frac{\sum_c p_{i,c,j} \, f_{i,c,t}}{\sum_c f_{i,c,t}}$$

where $p_{i,c,j}$ is the NetImmuno score for clonotype $c$ against candidate $j$ and $f_{i,c,t}$ is the reported repertoire frequency of that clonotype at time $t$. S is a frequency-weighted mean predicted probability on the interval [0, 1] computed over the patient's complete bulk repertoire. Longitudinal change was expressed relative to the pre-vaccination value for the same patient and candidate, and changes were averaged across candidates within each week-16 ELISpot response group.

Score trajectories were evaluated at the raw source sampling times rather than at pooled stages, so the number of time points differs between patients. No dispersion estimate was computed and no significance test was applied.

Repertoire sequence composition was analyzed separately from the score trajectories, using the complete processed bulk-TRB abundance table and seven harmonized treatment-associated stages: pretreatment, priming weeks 3–4, week 8, week 12, week 16, late vaccination weeks 20–24, and post-PD-1 or long-term follow-up. Where two source measurements fell within one stage, sequence-level frequencies were averaged across them. Stages without an available sample were left empty and were not imputed.

Five four-residue CDR3β motif families were examined — SGNT, GRNE, GSNQ, ASTA and PGSG — which were the top-ranked motifs from a preceding exploratory enrichment analysis of this cohort comparing ELISpot-positive with ELISpot-negative candidates over the top expanding clonotypes per candidate. Motif occurrence was defined as an exact contiguous substring match within the CDR3β core, after removing an initial C residue and a terminal F or W residue when present. For each patient, stage and family, the reported value is the summed reported repertoire frequency of all clonotypes carrying that family, expressed as a percentage of that patient's bulk TRB repertoire at that stage. Families were quantified independently, so a clonotype carrying two families contributes to both.

**a**

Benchmark composition

| Benchmark | Examples | Positives | Negatives | Unique peptides | HLA-I alleles | Peptide length |
|---|---|---|---|---|---|---|
| IMMREP22 | 3,671 | 618 | 3,053 | 17 | 1 | 8–10 |
| IMMREP23 | 3,480 | 596 | 2,884 | 20 | 6 | 8–11 |
| PISTE | 2,550 | 425 | 2,125 | 61 | 17 | 8–11 |
| Lu et al. unseen | 134 | 67 | 67 | 14 | 7 | 9–9 |

**b** **c**

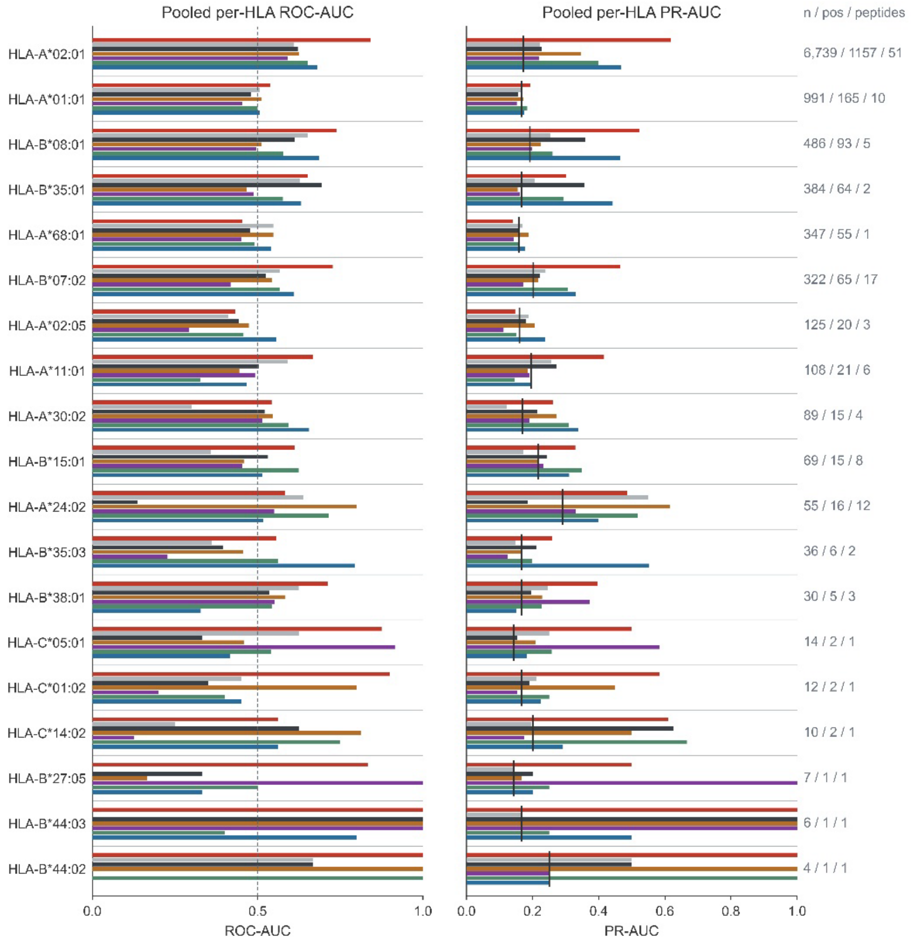


**d** **e**

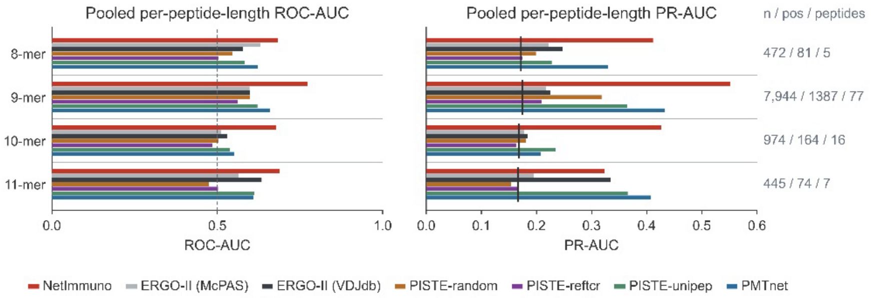

**Supplementary Figure 1. Benchmark composition and pooled HLA- and peptide-length-stratified performance across TCR–pMHC benchmarks.**

**a)** Composition of the IMMREP22, IMMREP23, PISTE, and Lu et al. unseen benchmark datasets, including total examples, positive and negative examples, unique peptides, HLA-I alleles, and peptide-length range.

**b)** ROC-AUC after pooling all four benchmark datasets and stratifying predictions by HLA-I allele. Bars show method-specific performance for each allele. The dashed vertical line denotes random discrimination (ROC-AUC = 0.5).

**c)** Corresponding PR-AUC after HLA-I allele stratification. Numbers at right indicate the total number of examples, positive examples, and unique peptides for each HLA stratum (n / pos / peptides). Vertical reference lines indicate the positive-class prevalence for each stratum.

**d)** ROC-AUC after pooling all benchmark datasets and stratifying predictions by peptide length (8–11 amino acids). The dashed vertical line denotes ROC-AUC = 0.5.

**e)** Corresponding PR-AUC after peptide-length stratification. Numbers at right indicate total examples, positive examples, and unique peptides for each peptide-length stratum, and vertical reference lines indicate the corresponding positive-class prevalence. Stratified comparisons include methods for which exact per-example predictions could be aligned with HLA allele and peptide-length annotations. Low-support HLA strata are shown for completeness and should be interpreted descriptively.

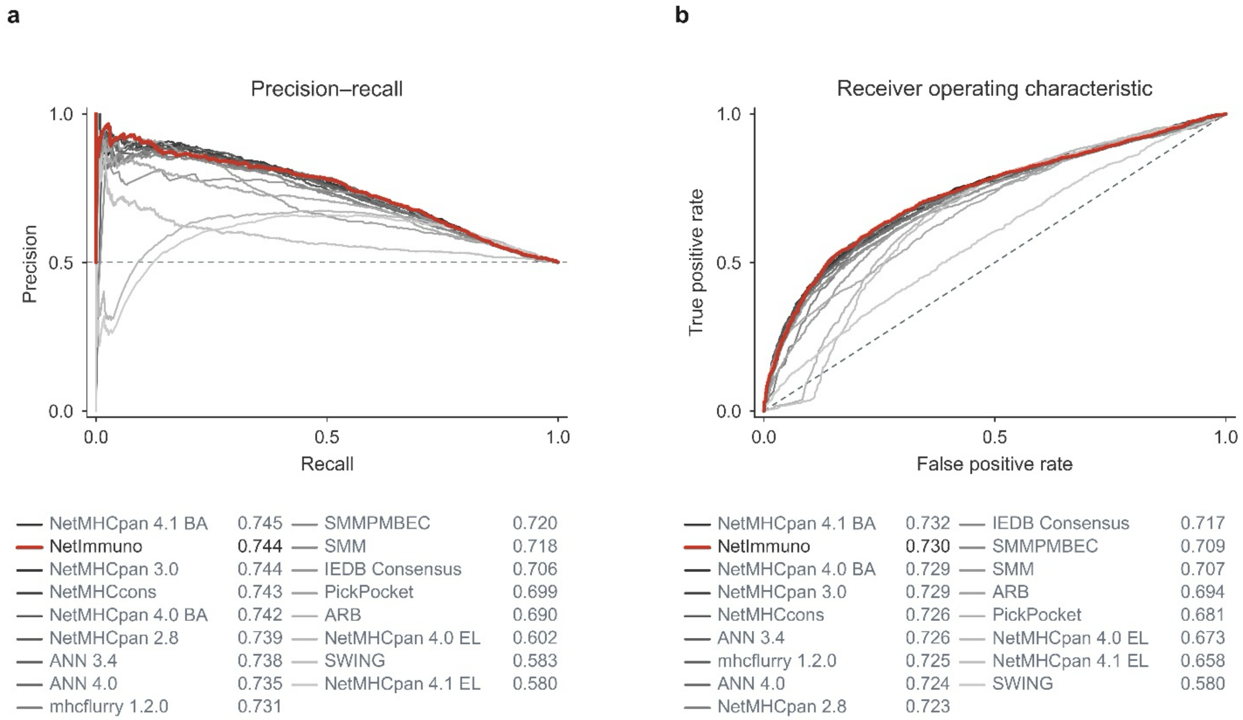


**Supplementary Figure 2. Strict-overlap benchmark of MHC binding prediction methods.** Performance of NetImmuno and existing MHC binding/immunogenicity prediction tools on the strict-overlap benchmark set. The evaluation included 4,153 shared peptide–MHC examples with valid scores across usable tools, including 2,081 binders and 2,072 non-binders. **a)** Precision–recall curves. NetMHCpan 4.1 BA achieved the highest PR-AUC, while NetImmuno performed comparably. **b)** ROC curves on the same benchmark set. NetMHCpan 4.1 BA achieved the highest ROC-AUC, followed closely by NetImmuno. IC50-like prediction scores were reoriented so that higher scores indicate stronger predicted binding.

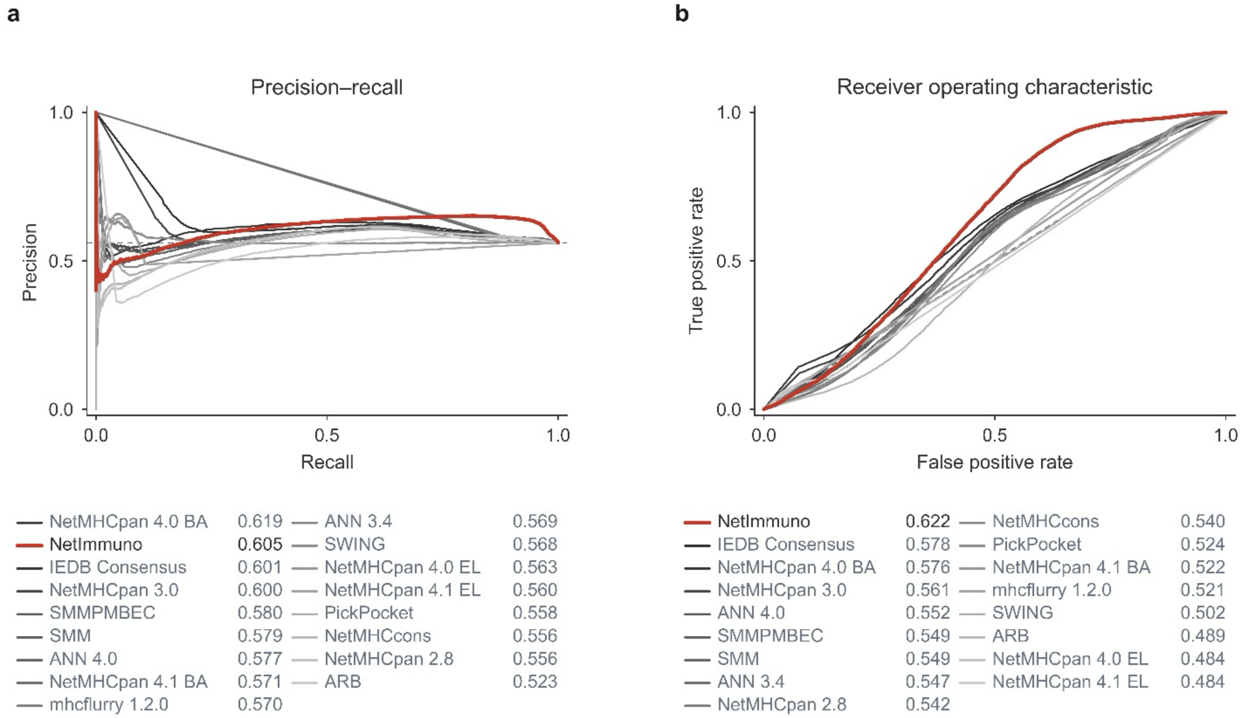


**Supplementary Figure 3. Universal benchmark of MHC binding prediction methods.** Performance of NetImmuno and existing MHC binding/immunogenicity prediction tools on the universal benchmark set. **a)** Precision–recall curves. NetMHCpan 4.0 BA achieved the highest PR-AUC, while NetImmuno showed competitive performance. **b)** ROC curves on the same benchmark set. NetImmuno achieved the highest ROC-AUC, followed by IEDB Consensus and NetMHCpan 4.0 BA. Missing prediction scores were filled with −1 before score orientation, and IC50-like scores were reoriented so that higher values indicate stronger predicted binding.

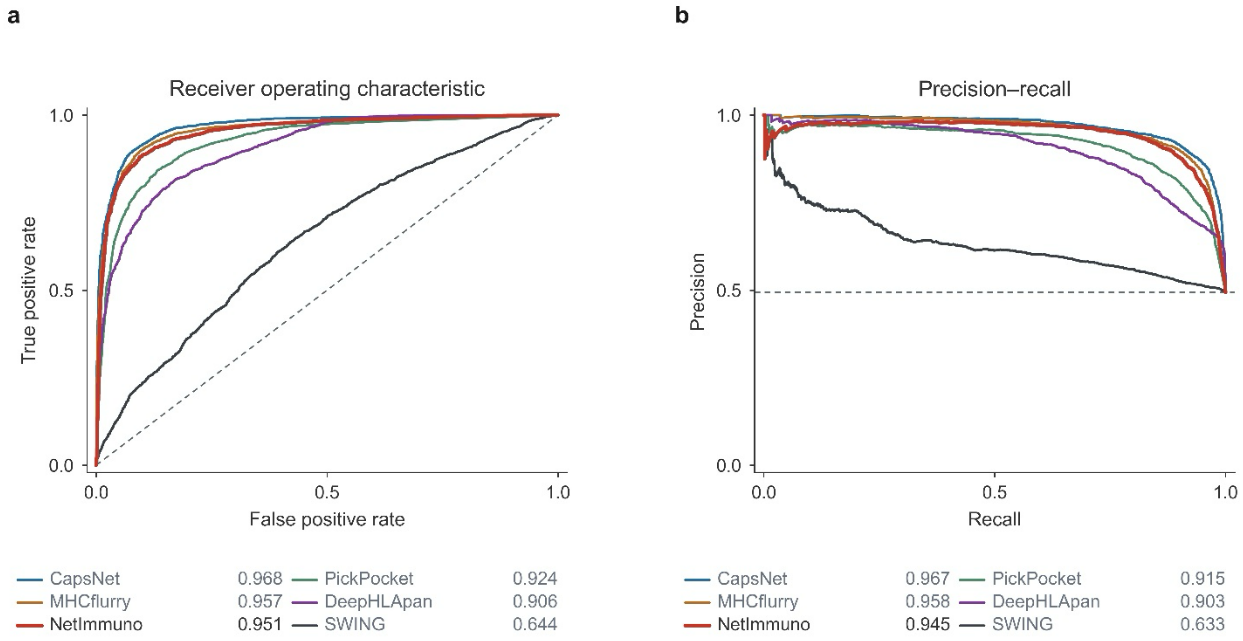


**Supplementary Figure 4. Benchmark evaluation of NetImmuno on the ConvNeXt-MHC MHC-binding benchmark.**
Performance of NetImmuno and existing MHC-binding/immunogenicity prediction methods on the ConvNeXt-MHC benchmark dataset. **a)** ROC curves comparing model discrimination performance. NetImmuno achieved competitive ROC-AUC performance compared with established methods, including CapsNet-MHC, NetMHCpan, PickPocket, DeepHLApan, and SWING. **b)** Precision–recall curves on the same benchmark dataset, highlighting model performance under class-imbalanced evaluation. The positive prevalence is shown as a dashed baseline. Missing prediction scores were filled with −1 before score orientation, and IC50-like scores were reoriented so that higher values indicate stronger predicted binding.

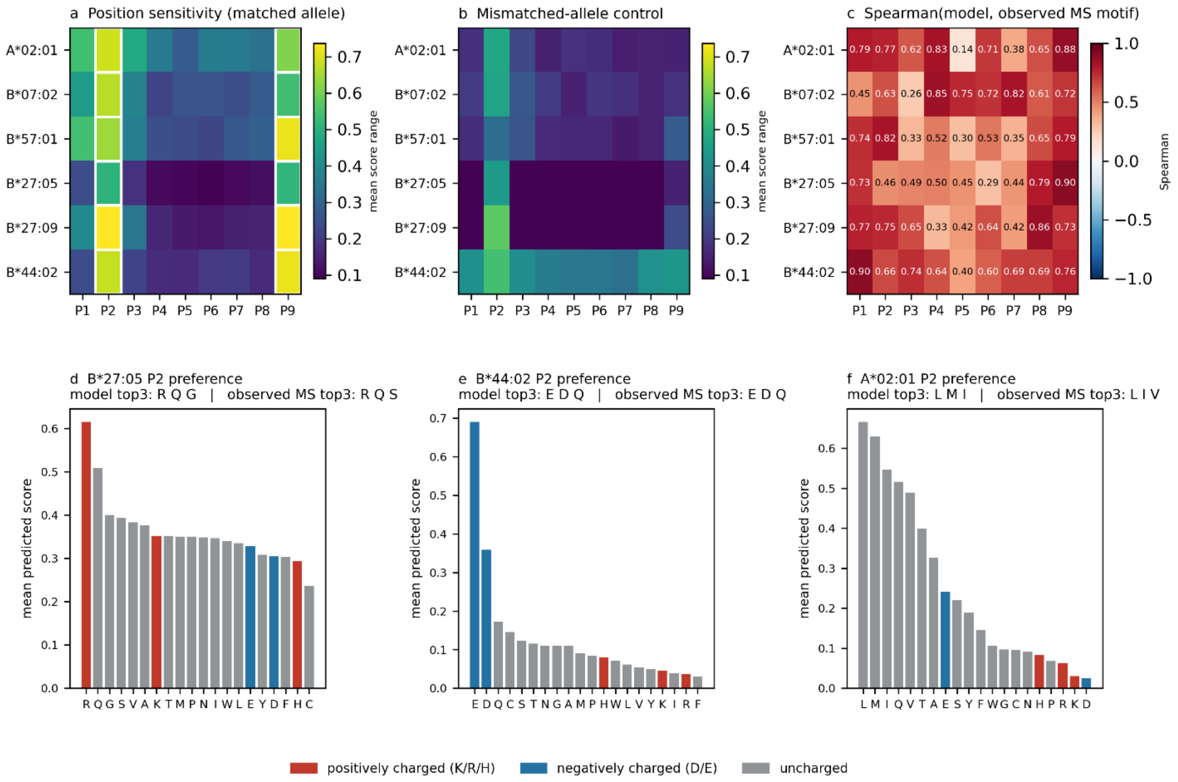


**Supplementary Figure. 5 | Recovery of MHC class I peptide-binding anchor positions and allele-specific amino-acid preferences by computational mutagenesis.**

**a)** Position-wise sensitivity of the pretrained peptide–MHC (pMHC) prediction branch to systematic amino-acid substitution across six HLA class I alleles (HLA-A*02:01, B*07:02, B*57:01, B*27:05, B*27:09, and B*44:02). For each allele, 50 nine-residue peptides were selected from experimentally identified MHC-eluted ligands, and all 20 amino acids were evaluated at each peptide position. Positions P2 and P9 showed prominent substitution sensitivity, consistent with established MHC class I peptide-binding anchor positions.

**b)** Position-wise substitution sensitivity under mismatched-HLA controls, in which the reference peptides were evaluated using noncognate HLA pseudosequences. These controls assess allele dependence of the predicted positional sensitivity patterns; the magnitude of the changes varies across alleles.

**c)** Spearman correlations between model-derived position-specific amino-acid preferences and experimentally observed peptide-binding motifs from the MHC Motif Atlas. Positive correlations at the canonical anchor positions indicate agreement between learned sequence preferences and experimental ligand motifs.

**d–f)** Model-derived amino-acid substitution preferences at peptide position P2 for HLA-B*27:05 (d), HLA-B*44:02 (e), and HLA-A*02:01 (f). The model favored arginine (R) for HLA-B*27:05, glutamate (E) for HLA-B*44:02, and leucine (L) for HLA-A*02:01, consistent with the corresponding experimentally observed peptide-binding motifs. These analyses evaluate the pretrained pMHC presentation component rather than the TCR–pMHC recognition model.

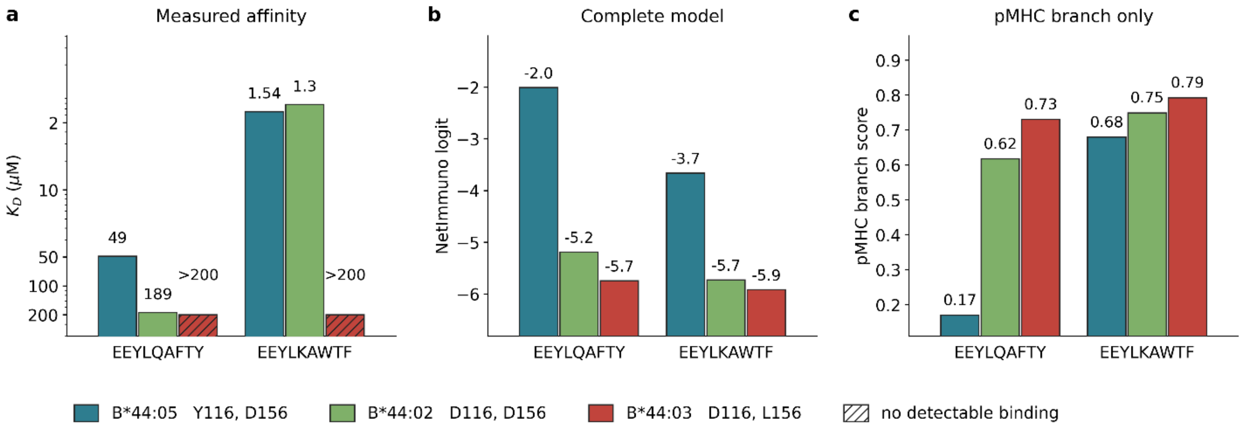


**Supplementary Figure. 6 | HLA-B*44 micropolymorphisms alter experimentally measured TCR–pMHC binding and NetImmuno recognition predictions.**

**a)** Experimentally measured binding affinities (K_D, µM) for the LC13 TCR interacting with two peptide ligands (EEYLQAFTY and EEYLKAWTF) presented by three closely related HLA-B*44 subtypes: B*44:05 (Y116/D156), B*44:02 (D116/D156), and B*44:03 (D116/L156). Affinity measurements were obtained from published surface plasmon resonance studies[18, 19]. Lower K_D values indicate stronger binding. Hatched bars denote interactions for which binding was not detected within the reported assay range (K_D > 200 µM).

**b)** Recognition logits predicted by the complete NetImmuno model for the same TCR–peptide combinations while varying the HLA subtype. Higher logits indicate greater predicted recognition. For both peptides, B*44:03 received the lowest predicted score, consistent with its experimentally undetectable binding. For EEYLQAFTY, the predicted subtype ranking agreed with the experimentally measured affinity ranking; for EEYLKAWTF, the model reversed the order of B*44:02 and B*44:05, whose measured affinities were similar.

**c)** Predictions from the pretrained pMHC branch alone for the corresponding peptide–HLA combinations. Unlike the complete recognition model, the pMHC branch assigned the highest scores to B*44:03 for both peptides, demonstrating different HLA-subtype-dependent prediction patterns between the two model components. This illustrative case study involves one TCR and two peptides and does not establish a direct molecular recognition mechanism or generalizable HLA-dependent TCR residue preferences.

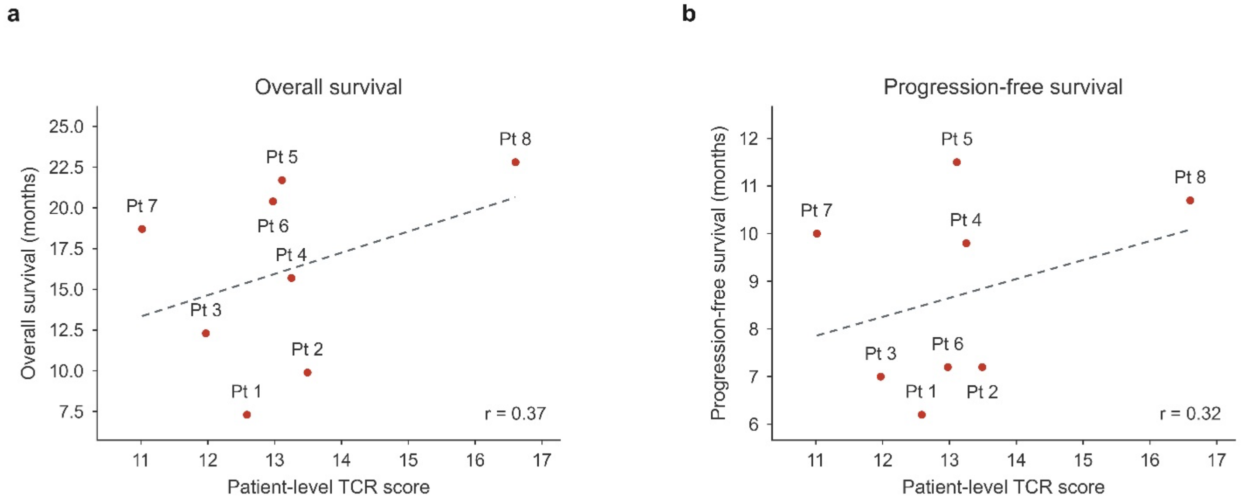



**Supplementary Figure 7. Association between patient-level NetImmuno TCR scores and clinical outcome in the glioblastoma neoantigen vaccine cohort.**

**a)** Association between the patient-level TCR score and overall survival across eight evaluable patients. Each point represents one patient, and the dashed line indicates the fitted linear regression trend. A positive but modest association was observed between the TCR score and overall survival (Pearson $r = 0.37$).

**b)** Association between the patient-level TCR score and progression-free survival in the same cohort. Higher TCR scores showed a similarly positive association with progression-free survival (Pearson $r = 0.32$). Given the small cohort size, these analyses were considered exploratory and were not interpreted as independent clinical validation.

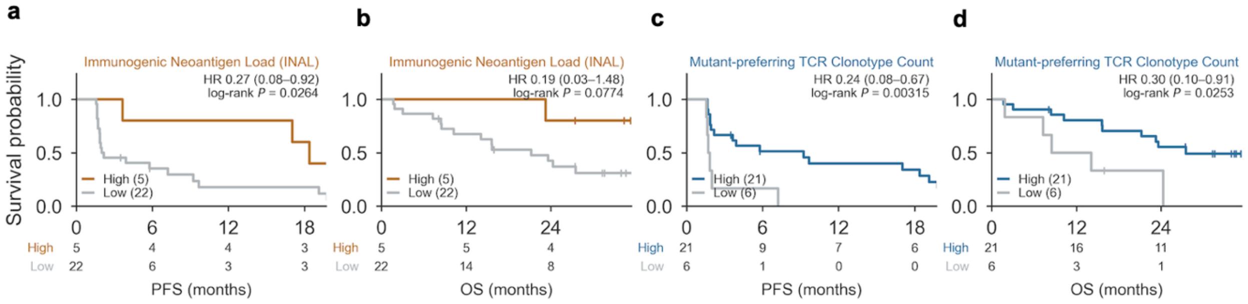


**Supplementary Figure 8. Kaplan–Meier analyses of progression-free survival and overall survival in the Nivolumab Evolution melanoma cohort.**

**a,b)** Kaplan–Meier analyses of progression-free survival (PFS; **a**) and overall survival (OS; **b**) in the Nivolumab Evolution melanoma cohort ($n = 27$), stratified by INAL. INAL was defined as the number of unique mutant peptide sequences with at least one predicted TCR interaction favoring the mutant over its matched wild-type counterpart. Patients were divided into high-INAL ($n = 5$) and low-INAL ($n = 22$) groups using the cohort mean. The corresponding hazard ratios (HRs) were 0.27 (95% CI, 0.08–0.92; log-rank $P = 0.0264$) for PFS and 0.19 (95% CI, 0.03–1.48; log-rank $P = 0.0774$) for OS. This peptide-level count was identical to matched mutant peptide burden in all 27 patients.

**c,d)** Kaplan–Meier analyses of PFS (**c**) and OS (**d**) in the same Nivolumab Evolution cohort, stratified by predicted mutant-preferring TCR clonotype count. This metric was defined as the number of unique pretreatment CDR3β clonotypes with at least one predicted mutant-over-wild-type recognition preference. Patients were divided into high-count ($n = 21$) and low-count ($n = 6$) groups using the cohort mean. The corresponding HRs were 0.24 (95% CI, 0.08–0.67; log-rank $P = 0.00315$) for PFS and 0.30 (95% CI, 0.10–0.91; log-rank $P = 0.0253$) for OS.

HRs and 95% confidence intervals were estimated using Cox proportional hazards models comparing the high and low groups, and P values were obtained from two-sided log-rank tests. Numbers at risk are displayed beneath the Kaplan–Meier curves. The Nivolumab analyses used patient-matched pretreatment CDR3β repertoires.

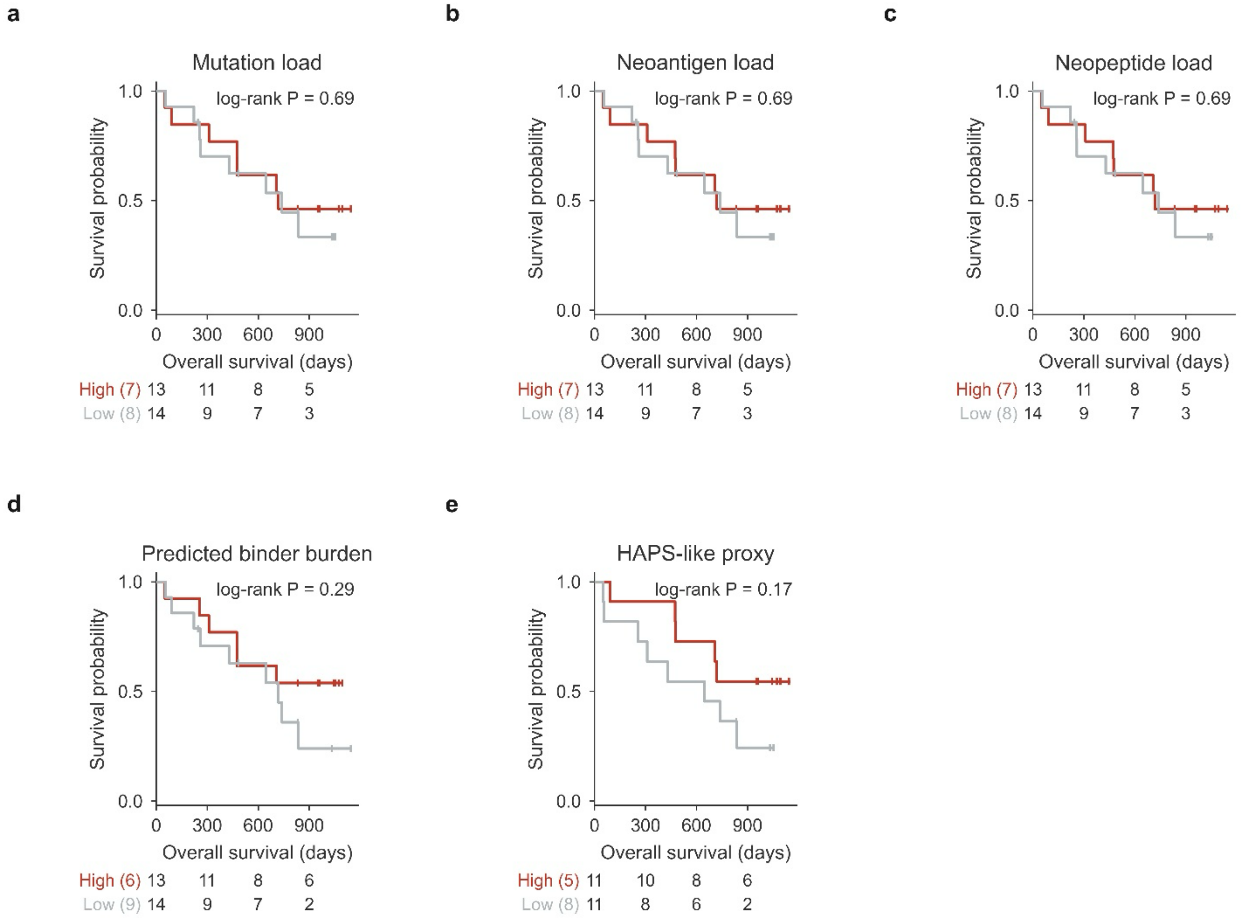


**Supplementary Figure 9. Survival analyses for burden- and presentation-related clinical comparators in the Nivolumab Evolution cohort.**

**a)** Kaplan–Meier analysis of overall survival after stratification by mutation load.

**b)** Corresponding analysis after stratification by neoantigen load.

**c)** Survival analysis after stratification by neopeptide load.

**d)** Survival analysis after stratification by predicted binder burden.

**e)** Survival analysis using a candidate-derived HAPS-like proxy motivated by prior work integrating HLA-I diversity with neoantigen presentation capacity.

High and low groups were defined using the same prespecified dichotomization rule within each analysis. Log-rank P values are shown in each panel, and numbers at risk are displayed below the corresponding survival curves. None of these comparator-based stratifications showed significant separation of overall survival.

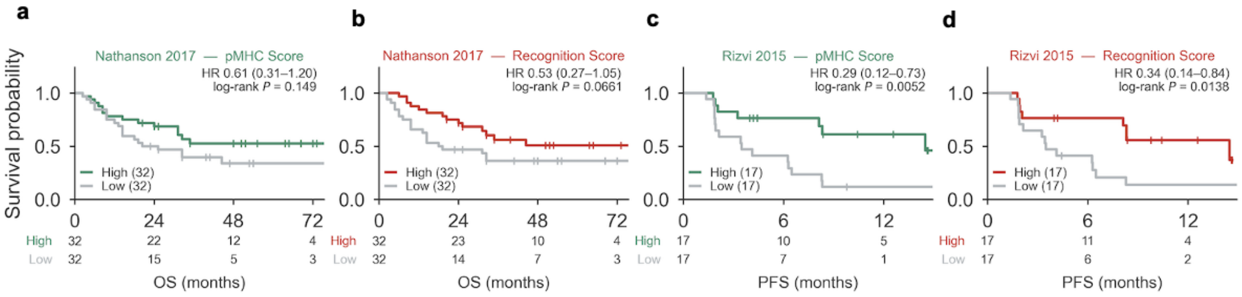



**Supplementary Figure 10. Kaplan–Meier analyses of overall survival in the Nathanson melanoma cohort and progression-free survival in the Rizvi NSCLC cohort.**

**a,b)** Kaplan–Meier analyses of OS in the Nathanson melanoma cohort ($n = 64$), stratified by patient-level pMHC Score (**a**) and Recognition Score (**b**). Patients were divided into high- and low-score groups using the respective cohort medians ($n = 32$ per group). The pMHC Score analysis yielded an HR of 0.61 (95% CI, 0.31–1.20; log-rank $P = 0.149$), whereas the Recognition Score analysis yielded an HR of 0.53 (95% CI, 0.27–1.05; log-rank $P = 0.0661$).

**c,d)** Kaplan–Meier analyses of PFS in the Rizvi NSCLC cohort ($n = 34$), stratified by patient-level pMHC Score (**c**) and Recognition Score (**d**). Patients were divided into high- and low-score groups using the respective cohort medians ($n = 17$ per group). Higher pMHC Score was associated with longer PFS (HR = 0.29, 95% CI, 0.12–0.73; log-rank $P = 0.0052$), as was higher Recognition Score (HR = 0.34, 95% CI, 0.14–0.84; log-rank $P = 0.0138$).

HRs and 95% confidence intervals were estimated using Cox proportional hazards models comparing the high and low groups, and P values were obtained from two-sided log-rank tests. Numbers at risk are displayed beneath the Kaplan–Meier curves. The Nathanson and Rizvi Recognition Scores were derived using independent disease-matched reference repertoires.

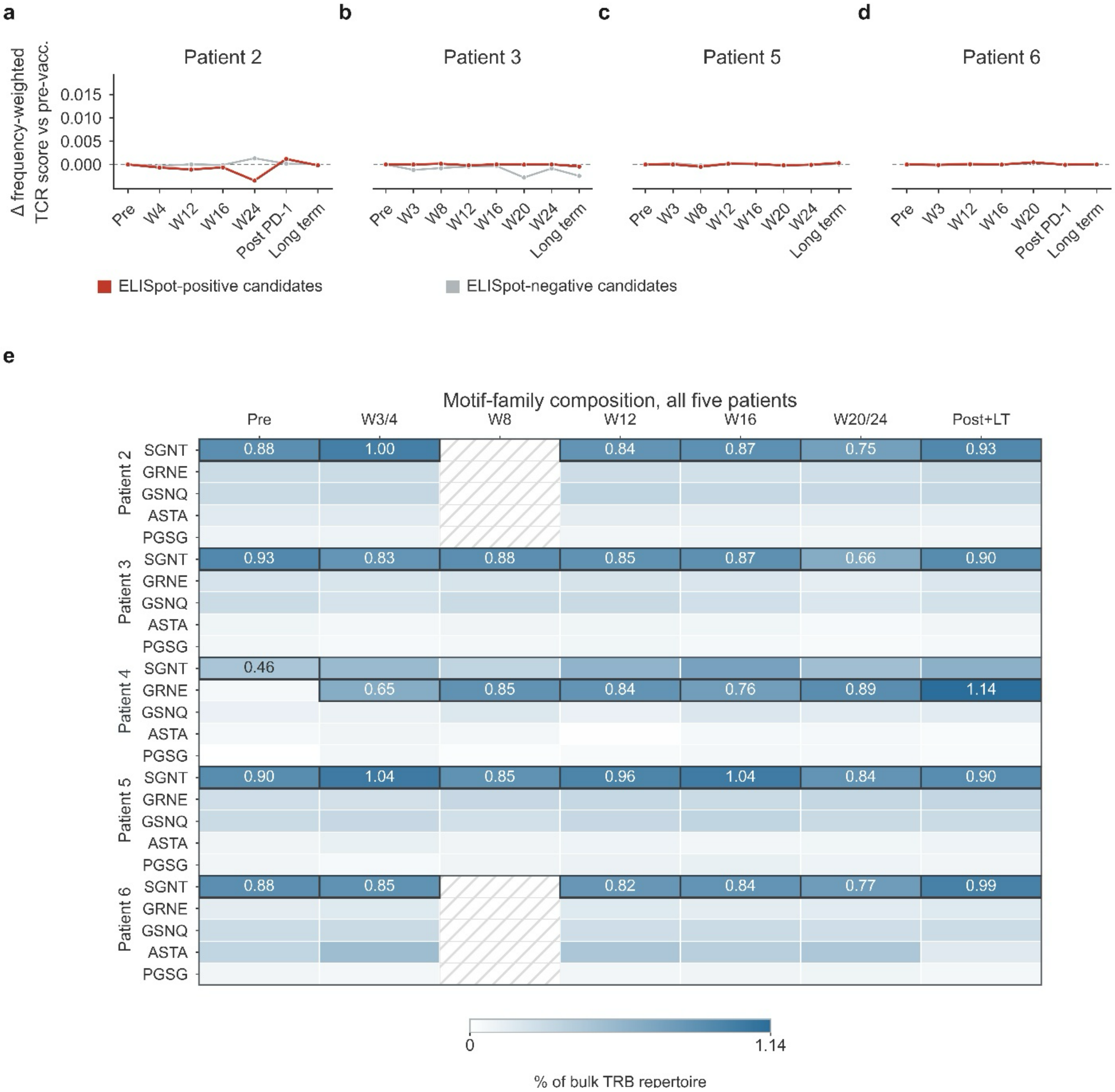


**Supplementary Figure 11. Longitudinal cohort context for repertoire-conditioned recognition and motif-family dynamics.**

**a–d)** Longitudinal changes in frequency-weighted NetImmuno TCR recognition scores relative to the pre-vaccination baseline for Patients 2, 3, 5, and 6, respectively. Candidate-level scores were summarized separately for peptide candidates with positive and negative published week-16 CD8 IFN-γ ELISpot responses. Sampling times correspond to the available source measurements for each patient and therefore differ across individuals.

**e)** Motif-family-associated repertoire composition across all five longitudinal patients. The heatmap shows the percentage of the bulk TRB repertoire attributed to five selected four-residue CDR3β motif families (SGNT, GRNE, GSNQ, ASTA, and PGSG) across harmonized sampling-stage groups. Numeric labels indicate motif-family repertoire frequencies where shown. Hatched cells denote unavailable sampling stages. Motif families were quantified independently and may overlap within clonotypes; therefore, the displayed frequencies should not be interpreted as mutually exclusive compositional fractions.

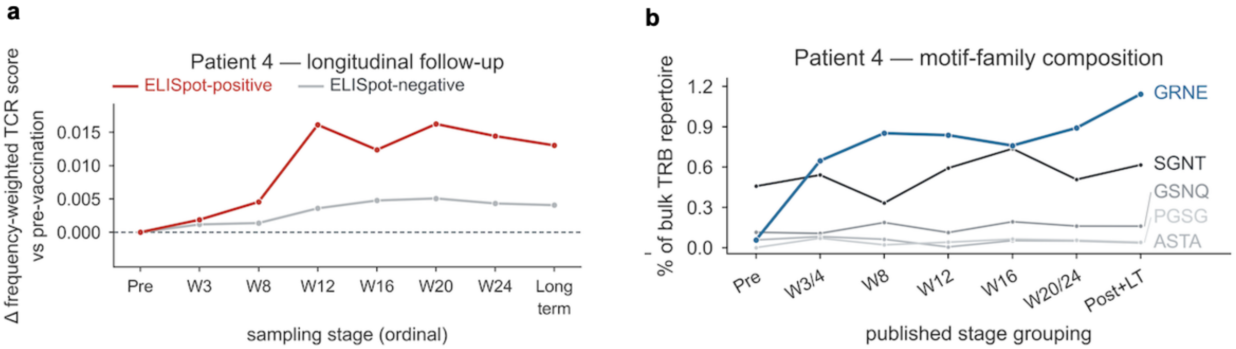


**Supplementary Figure 12. Longitudinal analyses in a single patient.**

**a)** Longitudinal changes in frequency-weighted NetImmuno recognition scores relative to the prevaccination baseline for Patient 4 in the personalized melanoma neoantigen vaccine cohort. Peptide–HLA candidates were grouped according to published week-16 CD8 IFN-γ ELISpot responses (two positive and 27 negative candidates). Candidate-level recognition predictions were weighted by the frequencies of corresponding CDR3β clonotypes at each available sampling time. The displayed frequency-weighted TCR score represents the change in frequency-weighted recognition score relative to baseline.

**b)** Longitudinal frequencies of five selected CDR3β motif families (SGNT, GRNE, GSNQ, ASTA, and PGSG) in Patient 4, expressed as percentages of the bulk TRB repertoire across available sampling stages. The GRNE motif-family frequency increased during follow-up, reaching approximately 1.14% of the repertoire at the post-PD-1 or long-term follow-up stage. The displayed motif-family composition represents the repertoire frequency of each motif family, quantified independently from CDR3β sequences and their observed abundances. Motif families are not mutually exclusive, and a clonotype matching multiple families contributes its reported frequency to each corresponding family. The late GRNE enrichment was predominantly driven by a single expanded clonotype with a previously published Epstein–Barr virus antigen annotation.

**Supplementary Table 1. Summary statistics of datasets used in this study.**

| Category | Dataset Name | Setting / Purpose | Number |
| --- | --- | --- | --- |
| MHC pretraining | MHC pretraining dataset (NetMHCpan[30] and MHCflurry[12]) | Pretraining | 4,925,585 peptide–MHC records |
| MHC benchmark | Universal benchmark[1] | Benchmark evaluation | 45,242 peptide–MHC pairs |
| MHC benchmark | Strict-overlap benchmark[1] | Benchmark evaluation | 4,153 peptide–MHC pairs |
| MHC benchmark | ConvNeXt-MHC benchmark[31] | Benchmark evaluation (**Supplementary Figure 4**) | 6,342 peptide–MHC pairs |
| MHC analysis | MHC Motif Atlas ligands[17] | Computational substitution analysis (**Supplementary Figure 5**) | 6 HLA alleles; 300 reference peptides; 108,000 scores |
| TCR training | TCR training dataset (VDJdb[32], PISTE UniPep[33]) | Supervised training | 987,731 labelled records |
| TCR training | Group-disjoint generalization splits | Unseen TCR, epitope, TCR–epitope and HLA evaluation | 16 held-out fits; 112,256–203,238 test records per fold |
| TCR benchmark | PISTE[33] | Benchmark evaluation | 2,550 labelled records |
| TCR benchmark | IMMREP22[34] | Benchmark evaluation | 3,671 labelled records |
| TCR benchmark | IMMREP23[35] | Benchmark evaluation | 3,480 labelled records |
| TCR benchmark | Unseen dataset from Lu et al[36]. | Benchmark evaluation | 134 labelled records |

| | | | |
| --- | --- | --- | --- |
| Structural analysis | TCR3d TCR–pMHC structures (peptides ≤ 9 aa)[37] | Contact-map analysis (**Figure 3**) | 147 structures |
| Structural analysis | TCR3d TCR–pMHC structures[37] | Alanine-scanning analysis (**Figure 3**) | 211 structures |
| Structural analysis | LC13 TCR–HLA-B*44 complexes[18, 19] | HLA micropolymorphism analysis (**Supplementary Figure 6**) | 6 TCR–peptide–HLA combinations |
| Independent validation | TESLA consortium cohort[20] | Neoantigen prioritization (**Figure 3n**) | 310 candidates; 3 patients; 4 validated |
| Independent validation | External melanoma TCR repertoire | TESLA repertoire-conditioned scoring (**Figure 3n**) | 16,436 TCRβ clonotypes (GSE234352, GSE229860) |
| Independent validation | EDGE prospective cohort[22] | Neoantigen prioritization (**Figure 3n**) | 104 candidates; 7 patients; 8 validated |
| Independent validation | External NSCLC TCR repertoire | EDGE repertoire-conditioned scoring (**Figure 3n**) | 51,535 paired TCRαβ clonotypes (GSE185205) |
| Reference TCR repertoire | Melanoma reference TCR repertoire | Patient-level recognition scoring (Nathanson and Van Allen) | 752 clonotypes (397 paired αβ; 355 β-only)( GSE225063, GSE234352, GSE294274, GSE308435, GSE347762) |
| Reference TCR repertoire | NSCLC reference TCR repertoire | Patient-level recognition scoring (Rizvi) | 1,809 clonotypes (1,471 paired αβ; 338 β-only)( GSE151537, GSE162499, GSE179994, GSE223500, GSE243013, GSE291406) |
| Clinical cohort | Rizvi 2015 (NSCLC)[25] | Clinical response and PFS (**Figure 3o**) | 5,574 MT/WT candidate pairs; 35 scored patients (31 response-evaluable; 34 PFS-evaluable) |
| Clinical cohort | Nathanson 2017 (melanoma)[26] | Clinical response and OS (**Figure 3o**) | 85,766 MT/WT candidate pairs; 64 patients |
| Clinical cohort | Van Allen 2015 (melanoma)[27] | Clinical response (**Figure 3o**) | 98,579 MT/WT candidate pairs; 110 scored patients (105 response-evaluable) |

| | | | |
|---|---|---|---|
| Cohort analysis | Nivolumab Evolution cohort[28] | Within-cohort prediction and survival analyses (**Supplementary Figure 8**) | 460,000 pretreatment TCR–pMHC prediction records; 27 patients |
| Clinical cohort | Glioblastoma neoantigen vaccine cohort[24] | Exploratory survival analysis (**Supplementary Figure 7**) | 8 patients; 102 peptide–HLA candidates |
| Clinical cohort | Longitudinal melanoma neoantigen vaccine cohort[38, 39] | Longitudinal recognition analysis (**Supplementary Figure 12**) | 142 peptide–HLA candidates; 5 patients |

**Supplementary Table 2. NetImmuno performance under downstream unseen-generalization settings**

| Setting | Fold | PR-AUC | ROC-AUC |
|---|---|---|---|
| Unseen TCR | 0 | 0.590 | 0.888 |
| | 1 | 0.577 | 0.884 |
| | 2 | 0.580 | 0.885 |
| | 3 | 0.590 | 0.887 |
| | 4 | 0.577 | 0.882 |
| **Mean ± SD** | | **0.583 ± 0.007** | **0.885 ± 0.002** |
| Unseen TCR–epitope combination | 0 | 0.578 | 0.884 |
| | 1 | 0.566 | 0.879 |
| | 2 | 0.568 | 0.876 |
| | 3 | 0.587 | 0.885 |
| | 4 | 0.609 | 0.893 |
| **Mean ± SD** | | **0.582 ± 0.018** | **0.883 ± 0.007** |
| Unseen epitope | 0 | 0.312 | 0.800 |
| | 1 | 0.231 | 0.645 |

| Setting | Fold | PR-AUC | ROC-AUC |
| --- | --- | --- | --- |
| | 2 | 0.108 | 0.230 |
| | 3 | 0.232 | 0.670 |
| | 4 | 0.223 | 0.618 |
| **Mean ± SD** | | **0.221 ± 0.073** | **0.593 ± 0.214** |
| Unseen HLA | 3 | 0.192 | 0.669 |

**Supplementary Table 3. NetImmuno performance under downstream unseen-generalization settings**

| Dataset | Model variant | Seed 42 PR-AUC | PR-AUC, mean ± SD | Seed 42 ROC-AUC | ROC-AUC, mean ± SD |
| --- | --- | --- | --- | --- | --- |
| **IMMREP22** | Full NetImmuno | 0.678 | **0.659 ± 0.027** | 0.864 | **0.847 ± 0.025** |
| | Random-frozen pMHC encoder | 0.565 | 0.579 ± 0.020 | 0.788 | 0.805 ± 0.023 |
| | Random-frozen TCR encoder | 0.635 | 0.643 ± 0.010 | 0.840 | 0.838 ± 0.003 |
| **IMMREP23** | Full NetImmuno | 0.475 | **0.470 ± 0.008** | 0.700 | **0.697 ± 0.005** |
| | Random-frozen pMHC encoder | 0.450 | 0.412 ± 0.053 | 0.698 | 0.690 ± 0.011 |
| | Random-frozen TCR encoder | 0.430 | 0.437 ± 0.009 | 0.692 | 0.686 ± 0.008 |
| **PISTE** | Full NetImmuno | 0.362 | **0.360 ± 0.002** | 0.583 | **0.589 ± 0.008** |
| | Random-frozen pMHC encoder | 0.135 | 0.128 ± 0.009 | 0.543 | 0.536 ± 0.010 |
| | Random-frozen TCR encoder | 0.109 | 0.122 ± 0.018 | 0.509 | 0.529 ± 0.029 |

| **Dataset** | **Model variant** | **Seed 42 PR-AUC** | **PR-AUC, mean ± SD** | **Seed 42 ROC-AUC** | **ROC-AUC, mean ± SD** |
| --- | --- | --- | --- | --- | --- |
| **Yanping Lu et al. unseen** | Full NetImmuno | 0.714 | 0.636 ± 0.111 | 0.637 | 0.588 ± 0.069 |
| | Random-frozen pMHC encoder | 0.555 | 0.595 ± 0.056 | 0.536 | 0.568 ± 0.045 |
| | Random-frozen TCR encoder | 0.591 | **0.657 ± 0.094** | 0.551 | **0.623 ± 0.102** |

**Supplementary Table 4. PDB structures used for contact-map analysis.**

**Supplementary Table 5. PDB structures used for mutation analysis.**

**Supplementary Table 6. Comparison of NetImmuno with agretopicity and foreignness in the TESLA validation cohort.**

| **Predictor or feature** | **Candidates** | **PR-AUC (AP)** | **ROC-AUC** | **Top-20** |
| --- | --- | --- | --- | --- |
| **NetImmuno combined** | 310 | **0.153** | **0.951** | **3/4** |
| Agretopicity (lower is better) | 307 | 0.077 | 0.605 | 1/4 |
| Foreignness (higher is better) | 310 | 0.015 | 0.502 | 0/4 |
